# Aberrant surface localization of intracellular proteins in AML expands the immunotherapeutically targetable landscape

**DOI:** 10.64898/2026.12.03.771253

**Authors:** Abhilash Barpanda, Szu-Ying Chen, Bonell Patiño-Escobar, Benson M. George, Trenton Peters-Clarke, Jolade Adebekun, Peiyuan Chai, Audrey Kishishita, Vipul Kumar, Sujata Walunj, Amit Prabhakar, Darwin W. Kwok, Sanjana Prudhvi, Khadija Kone, Snehal D. Ganjave, Rohit Bhadoria, Marko A. Thai Wiita, Rucha Deo, Sourobh Maji, Corynn Kasap, Amrik S. Kang, Sham Rampersaud, Jeremiah Wong, Nicole Lei, Veronica Steri, Huimin Geng, Aaron C. Logan, Kevin K. Leung, Akiko Hata, Benjamin J. Huang, Jonathan M. L. Ostrem, Andrej Sali, James A. Wells, Ryan A. Flynn, Arun P. Wiita

## Abstract

Immunotherapies have limited utility in acute myeloid leukemia (AML) due to lack of tumor-specific surface antigens. We use multiple methods of surface proteomics to comprehensively map the surfaceome of AML primary tumors and non-malignant comparators. We first identify CD209 as a promising AML antigen for antibody drug conjugate (ADC) targeting. We next examine the swath of identified proteins previously annotated as intracellularly localized. Through proteomic and biochemical validation, our data suggest multiple classes of typically intracellular proteins are aberrantly displayed on the AML surface. We specifically probe Golgi-annotated GORASP2, which we find via photocatalytic proximity labeling to have similar interactors to canonical AML membrane proteins. We validate GORASP2 as localized to the surface of AML tumors but not other cells, and can be targeted by an ADC. Together, our findings expand the AML surface landscape and suggest non-canonical protein localization on the plasma membrane represents an exploitable therapeutic feature in cancer.

## Introduction

Cell surface-targeting immunotherapies such as chimeric antigen receptor (CAR) T cells, bispecific T-cells engaging antibodies (TCEs), and antibody-drug conjugates (ADCs), are among the most exciting modalities in cancer therapy. While these agents have made significant impacts in several cancers, such as CD20-targeting monoclonal antibodies in B-cell cancers, BCMA-targeting CAR T-cells in multiple myeloma, and HER2-targeting ADCs in breast cancer^1-3^, a major bottleneck in extending their reach is a lack of antigens known to be expressed exclusively on tumor cells but not on essential normal tissues. The clinical problem of “on target, off tumor” toxicity is present in the majority of described solid tumor targets(4); among hematologic cancers, this issue is most prominent in acute myeloid leukemia (AML). In AML, leading targets that have been explored clinically include CD33, CD123, and CLL-1/CLEC12A(5,6). However, these targets are expressed on mature myeloid cells, hematopoietic stem and progenitors (HSPCs), and/or non-hematopoietic cells in addition to AML blasts(7). Particularly in the case of HSPCs, expression on these normal cells poses the risk of severe toxicity. Indeed, clinical trials of CD123-targeting CAR-Ts have led to significant toxicities and death(8). The approval of the CD33-targeting ADC gemtuzumab ozogamicin demonstrates the potential of antibody-based therapies in AML. However, this therapy has been associated with significant hepatotoxicity, likely due to CD33 expression on liver-resident macrophages(9). There remains a significant unmet need to identify additional therapeutic targets unique to AML tumor cells(10,11).

A fundamental challenge in advancing current immunotherapy is the incomplete and often biased understanding of the cancer cell surface proteome (“surfaceome”). Conventional strategies including genomics, transcriptomics, and antibody panels primarily highlight previously-annotated membrane proteins(12), potentially overlooking the complexity and true scale of the tumor surfaceome. Critically, these analyses typically rely on surface annotations extrapolated from healthy cell and tissue biology, assuming the same rules of protein trafficking and localization apply in malignancies. However, recent studies have raised the hypothesis that tumor cells may bend these rules, leading to the aberrant surface expression of typically intracellular proteins. For example, we recently demonstrated using cancer cell lines that RNA binding proteins and glycoRNAs can organize into previously uncharacterized functional microdomains on the plasma membrane(14,15). In addition, recent work from our group demonstrates that the intracellular kinase SRC can be aberrantly inverted and exposed on the cell surface(13). Furthermore, we and others used candidate-based approach by flow cytometry to demonstrate that both the nucleolar RNA-binding protein NPM1 and the spliceosomal protein U5-snRNP200 are displayed at surface of primary AML tumors and can be immunotherapeutically targeted(15,16). Cumulatively, these findings suggest the cancer surfaceome cannot be fully inferred from transcriptomics or extrapolation from healthy databases and instead must be systematically catalogued through unbiased proteomic interrogations of primary tumors.

Motivated by these recent results, here we applied high-resolution surface proteomics to primary AML bone marrow samples across diagnostic, relapsed, and remission stages. Our investigation generated a comprehensive atlas of “canonical” (previously surface-annotated) and “non-canonical” (typically annotated as intracellular proteins) AML surface antigens, defined their specificity relative to healthy hematopoietic populations, and assessed functional interactomes of select AML surface antigens. We sought to bridge discovery to therapy by evaluating AML-specific proteins as candidates for immunotherapy targeting. We nominate CD209 as a promising and actionable canonical surface target in AML. We further validate several members of the AML non-canonical surfaceome and specifically identify GORASP2, previously solely annotated as a Golgi-localized protein, as a promising AML-specific immunotherapy target. Together, this work based on proteomics of primary tumors not only expands the therapeutic antigen space in AML but also establishes non-canonical surface proteins as a new class of clinically actionable surface targets in cancer.

## Results

### Defining the cell surface landscape of primary AML

We established a liquid chromatography-mass spectrometry (LC-MS) based workflow to profile the cell surface proteome of primary AML samples. Our primary surface proteomics approach employed the chemical strategy of periodate-based cell surface capture (CSC) for membrane protein biotinylation(17,18) (**Supplementary Fig. 1A**). Our discovery dataset employed 73 viably cryopreserved specimens, derived from either bone marrow or peripheral blood of adult patients at our institution: 31 newly diagnosed AML samples (AML-Dx), 26 AML samples relapsed after at least one line of therapy (AML-Rel), and 16 AML remission samples (AML-Rem). Due to limited availability of longitudinal samples, analyzed samples in each category were largely derived from independent patients (**Supplementary Table 1)**. AML tumor samples were confirmed by clinical immunophenotyping to include >80% blasts in the analyzed specimen, whereas remission samples were <5% blasts (**Supplementary Table 1**). This sample selection allowed us to more directly compare quantitative proteomic findings derived from tumor cells versus those from largely non-malignant hematopoiesis in remission samples. After acquisition, we evaluated data-dependent acquisition (DDA) mass spectrometry data by Gene Ontology (GO), finding, as expected, prominent overrepresentation of plasma membrane-associated compartments (**Supplementary Fig. 1B**). This result confirms the dataset as a resource for cell surface antigen discovery (**Supplementary Fig. 1B**). Across AML-Dx, AML-Rel, and AML-Rem primary samples, we detected 1941 membrane proteins as annotated by SwissProt GOCC plasma membrane database (termed here the “canonical” surfaceome; **Supplementary Table 2A**). Intersection analysis across AML-Dx, AML-Rel, and AML-Rem found 1,498 surface proteins common to all three groups, with 298 identified in both AML-Dx and -Rel samples but not AML-Rem (**Fig. 1A-B, Supplementary Fig. 1C-D**). Quantitative analysis comparing newly diagnosed AML and remission samples identified 567 canonical surface proteins as significantly upregulated in AML, while approximately 104 surface proteins were downregulated in AML compared to remission samples (**Fig. 1C, Supplementary Table 2B**). Comparison of relapsed AML to newly diagnosed and remission samples revealed potential therapy-associated surface remodeling, with relapsed samples exhibiting selective enrichment of adhesion and signaling proteins such as ITGAV, KIT, FN1, TGFB1, and MERTK (**Figs. 1D-E, Supplementary Table 2C-D**). Using unbiased hierarchical clustering analysis, we found that significantly upregulated surface proteins did not show any prominent association with AML tumor genotype (**Fig. 1F**).

**Figure 1.**
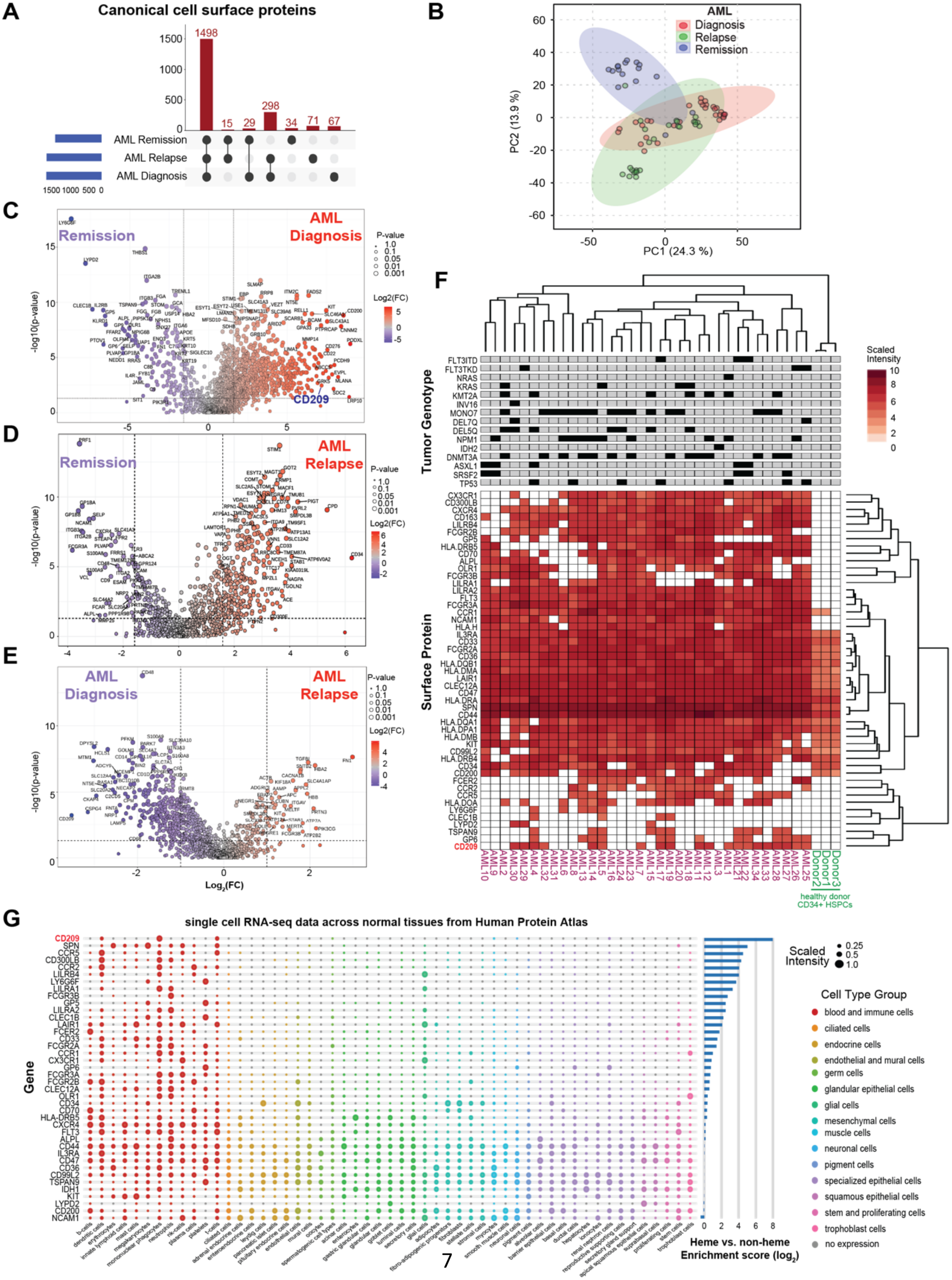
The surface landscape of primary AML. (**A**) UpSet plot showing overlap of canonically annotated surface proteins identified across newly diagnosed AML, relapsed AML, and remission samples following cell surface labeling and quantitative proteomic analysis. Proteins uniquely or preferentially detected in AML samples define a disease-associated canonical surfaceome. (**B**) Principal component analysis (PCA) of canonical surface proteomic profiles from newly diagnosed AML (n=31), relapsed AML (n=26), and remission samples (n=16). AML samples segregate distinctly from remission, with relapsed samples exhibiting a partially distinct surface proteomic state consistent with therapy-associated remodeling. (**C**) Volcano plot comparing newly diagnosed AML (n=31) versus remission samples (n=16), identifying canonical surface proteins significantly enriched in AML, p value < 0.05 and |log_2_FC| > 2. (**D**) Volcano plot comparing relapsed AML (n=26) versus remission samples (n=16), p value < 0.05 and |log_2_FC| >2. (**E**) Volcano plot comparing newly diagnosed (n=31) versus relapsed AML (n=26), p value < 0.05 and |log2FC| >1.5. (**F**) Heatmap showing the abundance of significantly enriched canonical AML surface markers across individual AML samples, stratified by recurrent mutational subtypes. Relative expression of these markers is shown alongside three independent CD34⁺ hematopoietic stem and progenitor cell (HSPC) samples, enabling direct comparison between AML and normal progenitor compartments. (**G**) Single-cell expression landscape of canonical AML surface markers across human cell types. Dot plot showing scRNA-seq-based expression of significant canonical AML surface markers across major Human Protein Atlas (HPA) cell-type groups (x-axis). Dot size reflects relative group-level expression, calculated as the mean normalized counts per million (nCPM) aggregated within each cell-type group (log₁₀(mean[nCPM + 1])) and min-max scaled to 0-1 within each gene. Dot color denotes HPA cell-type class; grey indicates no detectable expression. Genes are ordered by a hematopoietic (heme) to non-heme cell enrichment score (right), defined as the log₂ ratio of the fraction of blood and immune cell-type groups with detectable expression (mean nCPM > 0.2) to the fraction of all other cell-type groups with detectable expression.

This dataset derived from primary human samples provides a rich source of information on both AML biology and disease-relevant biomarkers. We specifically sought to exploit our surfaceome data to identify potential immunotherapy targets. To this end, we first evaluated the ability of our identified markers to minimize the “on target, off tumor” toxicity phenotype which has negatively impacted other AML surface targets. We thus integrated our AML surfaceome data with publicly available single-cell RNA-seq data in the Human Protein Atlas(19,20) as well as bulk RNA-seq from sorted immune cell populations in the Monaco dataset(21). Using this transcriptional data from normal, non-diseased donor tissues, we specifically asked 1) whether proteins significantly upregulated at the AML cell surface were also expressed across other myeloid or lymphoid cellular subtypes; 2) whether a given marker was also expressed at detectable levels in non-hematopoietic tissues. This analysis confirmed, as expected, that several previously explored AML targets such as *IL3RA* (CD123), *CD33*, *FLT3*, and *CD38* showed marked expression across normal immune cells and/or non-hematopoietic tissues (**Fig. 1G**). In the case of *IL3RA*, for example, we specifically noted expression in endothelial cells, a known cause of significant toxicity for CD123-targeting agents(8), thereby reducing the ratio of hematopoietic cell expression to non-hematopoietic expression (**Fig. 1G**, *far right*). Through this analysis, we were intrigued by CD209, also known as DC-SIGN, a marker previously associated only with activation of specific subtypes of dendritic cells(22). This marker showed among the highest ratios of hematopoietic to non-hematopoietic transcript expression and had not, to our knowledge, previously been investigated as an AML immunotherapy target. For further evaluation of safety, we also performed surfaceome analysis on *ex vivo*-expanded, normal donor-derived CD34+ hematopoietic progenitor cells. While targets such as CD123/IL3RA, CD33, FLT3, and KIT showed prominent signal by mass spectrometry in normal CD34+ cells, consistent with prior literature(10), we found no proteomic signal for CD209 in hematopoietic progenitors (**Fig. 1F**). The Monaco immune cell atlas showed minimal *CD209* expression across normal immune cell types (**Supplementary Fig. 1E**). Tumor transcriptional data in The Cancer Genome Atlas (TCGA) was consistent with our proteomic results, with no genomically-defined AML subtype showing preferential *CD209* expression (**Supplementary Fig. 1F**). At the surface protein level, we observed that CD209 showed heterogeneous expression across tumor samples in our surfaceome data (**Fig. 1F**), indicating that it may not carry benefit for every AML patient. However, the potential for improved safety over previously described targets in this subset of CD209-positive patient tumors nominates CD209 as an attractive, AML-selective therapeutic target.

### Unbiased AML surfaceomics reveals potential for a large cohort of “non-canonical” membrane proteins

In the analysis above, we focused on the “canonical” AML surfaceome, comprised of experimentally-identified proteins that are annotated to be localized to the plasma membrane (**Fig. 2A**). However, across our primary sample analyses we identified an additional 4585 proteins that were not previously annotated in the SwissProt database as surface proteins (**Fig. 2B, Supplementary Fig. 2A**). In typical surface proteomic analyses, this set of proteins is thought to be noise in the assay, whether due to intracellular labeling of non-viable cells, or non-specific protein binding to streptavidin-coated beads. Such “background” proteins are therefore almost always discarded. However, recent studies from us and others led us to question this previous paradigm in the field. Specifically, using proteomic methods we recently showed across a series of cell line models that numerous RNA-binding proteins, previously only characterized to have intracellular localization, can traffic to the cell surface and form biologically-relevant micro clusters(14). Parallel flow cytometry-based, candidate-directed analyses in AML models and primary tumors provided strong evidence that both the nucleolar-annotated RNA-binding protein NPM1(15) and the U5-snRNP200(16) splicing factor could be frequently identified on the AML cell surface and immunotherapeutically targeted. The results from these prior studies led us to explore the hypothesis that our dataset may contain elements of a broader “non-canonical” surfaceome in primary AML.

**Figure 2.**
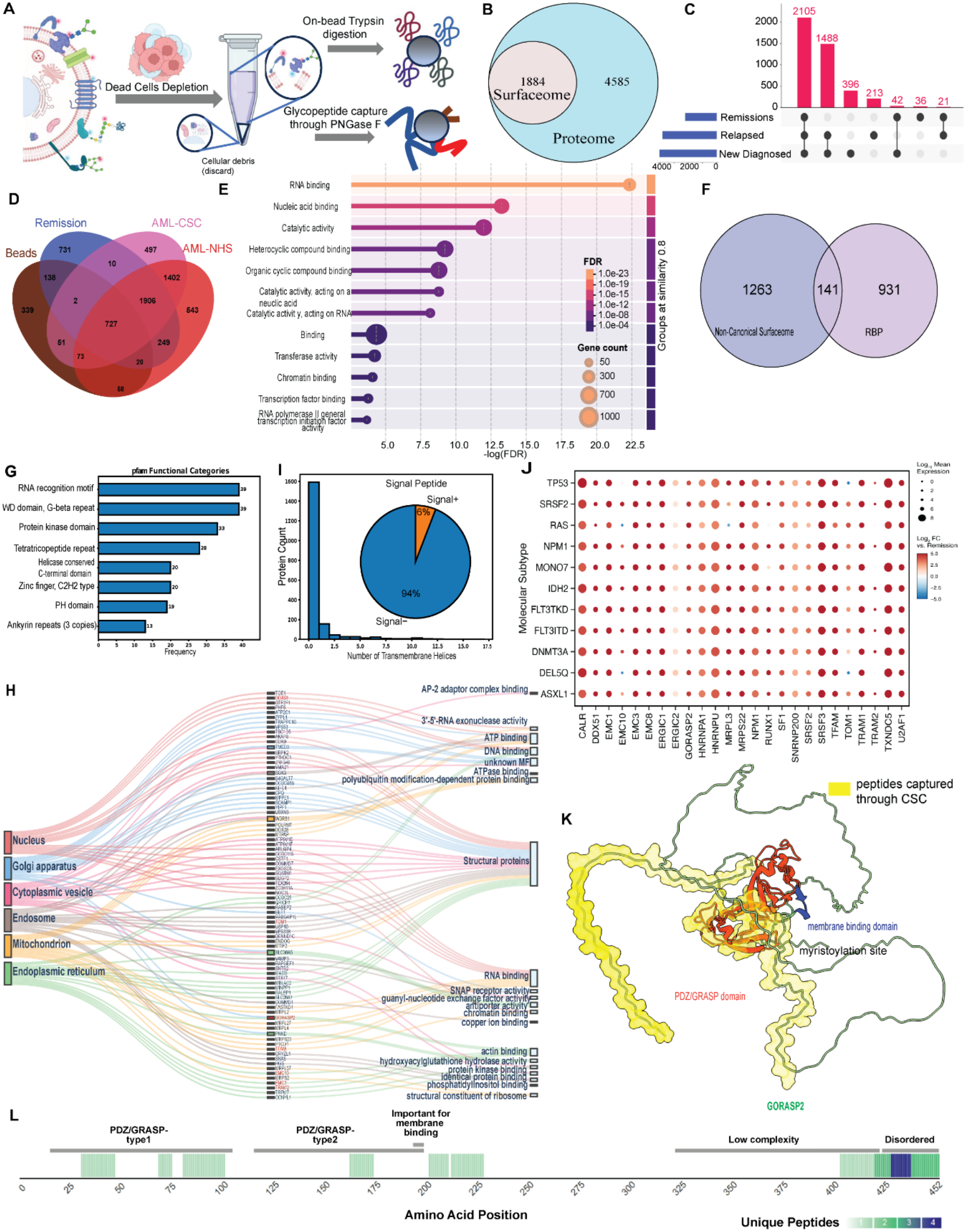
Unbiased AML surfaceomics reveals widespread non-canonical protein localization. (**A**) Experimental workflow for non-canonical surfaceome profiling using orthogonal cell surface labeling with biocytin hydrazide or sulfo-NHS-SS-biotin, followed by NeutrAvidin enrichment and quantitative LC-MS analysis. (**B**) Venn diagram showing experimentally captured annotated surfaceome and the total captured proteome indicating a substantial fraction of putative surface-labeled proteins falls outside classical membrane annotations. (**C**) UpSet plot showing overlap of all non-membrane-annotated, surface proteomics-identified proteins across newly diagnosed AML (n=31), relapsed AML (n=26), and remission samples (n=16). (**D**) Stringent filtering strategy used to define the non-canonical AML surfaceome. Proteins detected in AML samples labeled with both CSC and NHS (n=8) were compared to remission samples (n=16) and unlabeled AML samples with streptavidin bead pulldown controls (n=11). 1402 proteins uniquely detected in AML and absent from all controls were nominated as enriched for non-canonical surface candidates. (**E**) Gene Ontology (GO) molecular function enrichment analysis of the non-canonical AML surfaceome from (D). Enrichment was assessed using a hypergeometric test with Benjamini-Hochberg correction for multiple testing. Dot position reflects enrichment significance (−log_10_ FDR), dot size indicates the number of genes contributing to each GO term, and color denotes FDR significance. (**F**) Overlap between the non-canonical AML surfaceome and annotated RNA-binding proteins (RBPs) shows the majority of putative non-canonical surface proteins are not classified as RBPs. (**G**) Pfam domain enrichment analysis of non-canonical surface proteins. (**H**) Distribution of predicted signal peptides and predicted transmembrane helices among non-canonical surface proteins based on primary sequence analysis. (**I**) Sankey plot integrating subcellular localization with functional annotations of non-canonical surface proteins. (**J**) Dot plot showing relative abundance of selected non-canonical surface protein-encoding transcript across AML molecular subtypes. (**K**) Structural model of putative non-canonical surface protein GORASP2 highlighting peptides captured by cell surface capture (CSC) labeling. (**L**) Linear domain architecture of GORASP2 showing PDZ/GRASP domains, low-complexity and disordered regions, and the distribution of unique peptides detected by surface proteomics along the protein sequence.

To further characterize this potential “non-canonical” AML surfaceome, we first chose a representative cohort of 8 primary AML samples and performed cell surface labeling with two orthogonal chemical strategies on each sample: lysine-reactive labeling with NHS-biotin, and labeling of N-linked or O-linked glycoproteins with biocytin hydrazide. To focus on AML-specific proteins, we further compared these datasets to the data from remission samples obtained above using biocytin hydrazide labeling (**Fig. 2C**). Finally, for 11 AML samples we performed cell lysis and incubated with streptavidin-coated beads, but without any surface labeling, offering a negative control to assess non-specific bead binding. We further eliminated contaminants commonly identified in the CRAPome(23). Through this analysis, we identified a set of 1402 non-membrane annotated proteins that appeared exclusively in the AML samples, were identified with both surface labeling chemistries, were identified with at least 2 unique peptides per protein, and did not appear in either remission or blank samples (**Figs. 2D, Supplementary Fig. 2B; Supplementary Table 3A-B**). While acknowledging that the use of cryopreserved specimens may still lead to significant background intracellular protein labeling in this dataset, we hypothesized that this set of proteins is likely to be enriched for the “non-canonical” primary AML surfaceome and therefore worth exploring further.

GO analysis of these putative AML-specific, non-canonical surface proteins found RNA-binding proteins (RBPs) had the strongest enrichment in this dataset (**Fig. 2E**). This result was encouraging as it was consistent with our prior analyses of tumor cell lines finding RBP-based display of surface glyco-RNAs(14), thus further supporting RBPs as major components of the “non-canonical” surfaceome. However, despite this enrichment, RBPs constituted only 10.1% (141 of 1402) of these proteins enriched for the non-canonical AML surfaceome (**Fig. 2F**). We found strong enrichment for several other classes of typically intracellular-annotated proteins including those carrying biological functions including DNA binding or enzymatic activity. Sequence analysis revealed strong enrichment of Pfam-annotated functional domains including not only RNA recognition motifs but also kinase domains and C2H2 type zinc finger domains (**Fig. 2G**). These findings support the notion that while RBPs may form a major portion of the AML non-canonical surfaceome, they are likely not the exclusive component. Integrating cellular compartment and molecular functions analysis revealed that proteins originating from diverse intracellular compartments may converge at the cell surface (**Fig. 2H**). Further sequence-based analysis revealed that only a small minority (6%) of these non-canonical proteins contained a predicted signal sequence, and only 16% included a sequence with homology to annotated transmembrane domains (**Fig. 2I; Supplementary Table 3C-D**). These findings may reflect why many “non-canonical” surface proteins not have been previously predicted to localize to the plasma membrane.

To prioritize non-canonical surface proteins for downstream validation, we first acquired an additional proteomic dataset to complement those above. Specifically, we analyzed PNGase F-released peptides from an additional 6 fresh (non-cryopreserved) CSC-labeled AML samples. Using fresh samples helps avoid artifacts of cryopreservation, while PNGase F release is known in the surface proteomics field to have increased specificity for glycosylated surface proteins, though decreased sensitivity compared to on-bead trypsinization(24). Using an +0.984 Da asparagine mass shift to identify putative N-glycosylation sites(17), we identified 218 putative non-canonical surface proteins that appeared in all three datasets of AML tumor samples (CSC on-bead digestion cryopreserved; NHS-biotin cryopreserved; CSC PNGaseF release fresh) but not any negative control sample (**Supplementary Fig. 2C**). These proteins potentially represent the highest confidence set of non-canonical AML-specific proteins; however, many relevant proteins may not be detected by PNGaseF release, leading to likely false negatives in this high-confidence list.

To spur further validation, we developed a composite scoring system integrating presence of signal peptide, predicted transmembrane helix, and membrane-associated Pfam domains, and applied this approach to the broader set of 1402 proteins (**Supplementary Fig. 2E**). A subset of these proposed non-canonical membrane proteins was evaluated for their encoding transcript expression across AML subtypes, finding minimal genotypic dependence (**Fig. 2J**). We mapped identified peptides onto available protein structures, finding these peptides displayed broad and spatially distributed coverage (**Fig. 2K-L, Supplementary Fig. 2F-I**). This result suggests that there are not frequent truncated isoforms of non-canonical proteins that are preferentially leading to cell surface display. Relevant to our recent finding of aberrant autophagosomal exocytosis exposing inner-leaflet anchored proteins on the extracellular face of tumors(13), only 23 of these 1402 proteins showed evidence of an N-myristoylation sequence motif (**Supplementary Fig. 2J**). Further analysis of AML tumor transcriptome compared to normal tissues identified widespread splicing aberrations in AML, consistent with prior literature(25), but only rare alternative splicing events that could drive aberrant transmembrane domain expression (**Supplementary Fig. 2K-P**). Taken together, the biological mechanisms driving aberrant surface expression of these diverse proteins in AML cannot be readily deduced solely from sequence analysis.

### Flow cytometry-based validation of surface expression for canonical and non-canonical surface antigens

The data above represent a unique surface proteomic dataset derived from primary AML tumors and remission samples. We next used flow cytometry to orthogonally validate both the top-scoring canonical and non-canonical surface proteins extracted from our analysis. We first evaluated canonical surface markers. Across a set of three genetically diverse AML cell lines (Nomo-1, THP-1, MV4-11), we confirmed expression of not only previously-proposed immunotherapy targets including CD33, CD123, CLL-1/CD371, and CD70, but also canonical targets that were promising from our analysis including CD209 and CD300LB (**Fig. 3A**). We then further extended this flow cytometry-based validation to a set of proposed non-canonical surface antigens with predicted transmembrane or membrane-binding domains from the analysis in **Fig. 2I**. Of these proteins chosen for validation, 5 (EMC10, TRAM1, ERGIC1, EMC3, GORASP2) were included in the set of 218 highest-confidence non-canonical surface proteins (**Supplementary Fig. 2C**), while 3 (DDX51, TOM1, TFAM) were only present in the broader 1402 protein dataset (**Fig. 2D**). We also note that of these proteins, only DDX51 and TFAM are well-characterized as RNA-binding proteins. Consistent with our proteomic analyses, we found positive flow cytometry signal for all antigens across AML cell lines (**Fig. 3B**). We then moved forward with flow cytometry validation on viably cryopreserved and thawed primary AML samples (*n* = 31 assessed for full panel of markers) of variable genotype (**Supplementary Table 1C**). To avoid intracellular labeling artifacts due to dead or dying cells with compromised plasma membranes, we specifically gated on live, singlet blasts (**Fig. 3C, Supplementary Fig. 3A**). All the tested markers showed positive signal for surface staining in 60% or more of primary samples (**Fig. 3D**, **Supplementary Fig. 3B**). These results provide initial validation that chosen non-canonical proteins may be cell surface localized in primary AML blasts.

**Figure 3.**
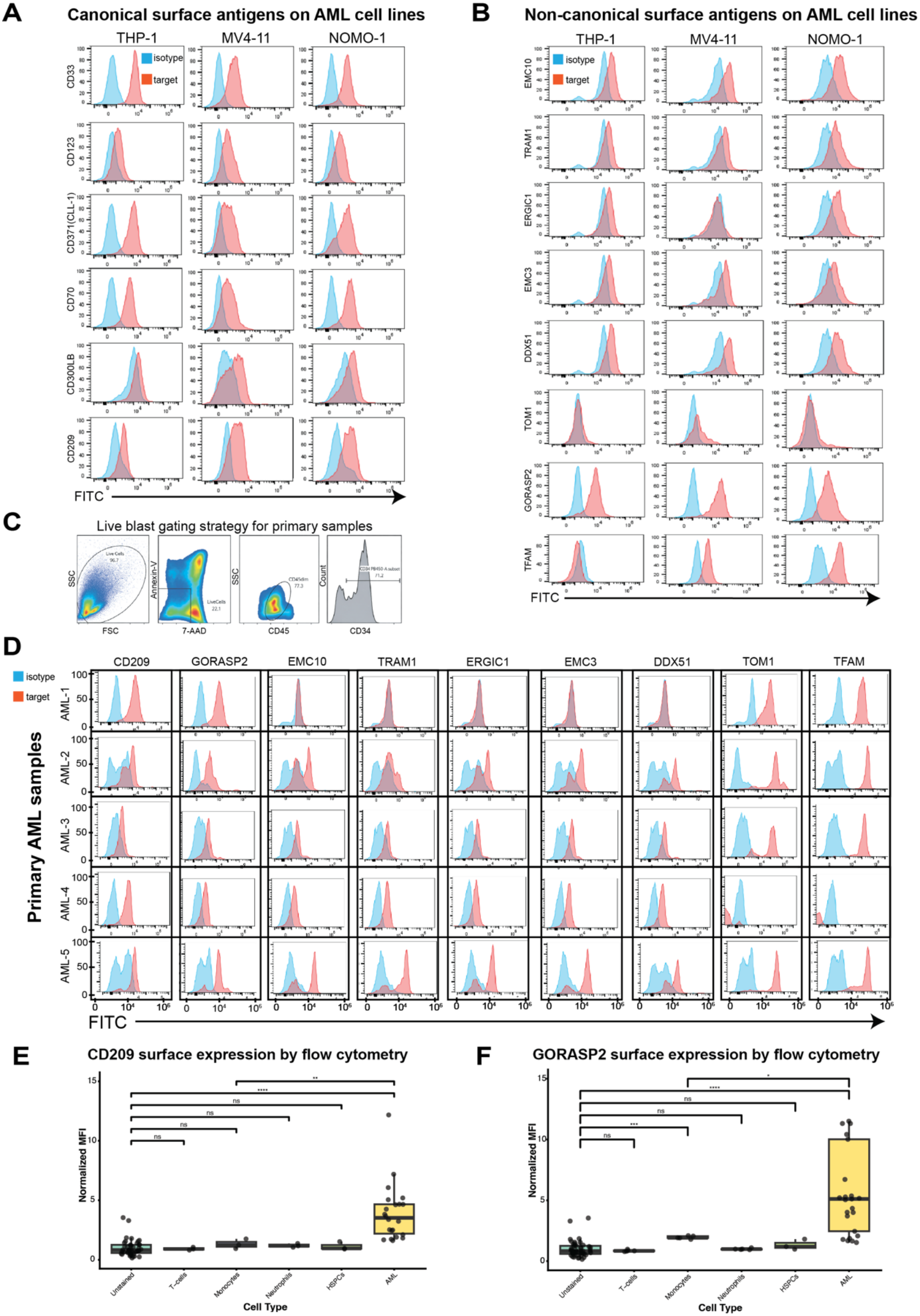
Flow cytometry validation of canonical and non-canonical AML surface targets. (**A**) Validation of canonical AML-associated surface antigens across noted cell lines. (**B**) Validation of non-canonical surface proteins (noted in figure) across same AML cell lines. (**C**) Representative gating strategy used for primary AML bone marrow samples. (**D**) Representative flow cytometry histograms showing surface expression of canonical and non-canonical candidates. (**E**) Expression analysis of CD209 and GORASP2 on peripheral blood mononuclear cells (PBMCs) (n=3 donors), CD34+ HSPCs (n=3 ex vivo-expanded donor samples), and AML tumor cells (n=31 total assessed). For normalization across samples, fold-change was calculated as the median fluorescence intensity (MFI) of CD34+ tumor cells for the target marker (CD209 or GORASP2) divided by the mean MFI of the unstained control for the corresponding sample type. For CD209 and GORASP2, samples with MFI fold-change >1.5 vs. unstained were considered positive and included in downstream analyses here (n=22 and n=25 of 38 total, respectively). *p*-values by one-sided Wilcoxon test (*p<0.05; \*\**p*<0.01; \*\*\**p*<0.005; \*\*\*\**p*<0.001).

As a first test of specificity for AML, we analyzed by flow cytometry peripheral blood mononuclear cells (PBMCs) from three normal donors. As expected, based on single cell RNA-seq analysis (**Fig. 1H**), CD209 showed minimal signal on mature myeloid cells and absent signal on other circulating hematopoietic cells, with significantly increased expression on CD209-expressing AML blasts (n=22 of 38 primary AML samples positive for CD209 expression, based on metric of >1.5-fold MFI over unstained control) (**Fig. 3E, Supplementary Fig. 3B-C**). Among the non-canonical surface candidates, we were particularly intrigued by the Golgi-annotated protein GORASP2, also known as GRASP55, given strong flow cytometry signal across all three AML cell lines (**Fig. 3B**). For both CD209 and GORASP2 we further performed flow cytometry on peripheral blood mobilized CD34+ HSPCs isolated from three healthy donors. We did not find any signal for CD209 or GORASP2 on HSPCs (**Fig. 3E-F**), consistent with our proteomic findings (**Fig. 1G**). GORASP2 showed limited expression on peripheral monocytes but significantly increased expression on AML blasts (n=25 of 38 samples positive for GORASP2 expression based on same metric as above) (**Fig. 3F**). Gating on CD34+/CD38-/Lin- cell populations from primary AML samples (n=6), thought to be enriched in leukemic stem cells (LSCs), showed expression of both GORASP2 and CD209 (**Supplementary Fig. 3D-E**). Together, these results support that both CD209 and GORASP2 are promising HSPC-sparing AML targets, while also supporting that the non-canonical surfaceome may allow identification of targetable AML antigens.

### Orthogonal validation of non-canonical surface antigens including GORASP2 supports localization to plasma membrane

Given our unexpected findings regarding the non-canonical surfaceome, we sought to more extensively validate the potential for non-canonical surface antigens to localize to the cell surface of AML tumor cells. We first performed ultracentrifuge-based isolation of plasma membrane, Golgi/ER, and cytosolic cellular fractions in MV4-11 and Nomo-1 AML models. Positive control Golgi or ER localized proteins (GM130, Calnexin, and ACBD3) did not show any Western signal in the plasma membrane fraction (**Fig. 4A**). In contrast, all evaluated non-canonical surface markers showed equivalent signal in both the plasma membrane fraction and ER/Golgi. This result supports that each of these proteins can distribute to the plasma membrane in AML, in addition to its typically-annotated subcellular localization.

**Figure 4.**
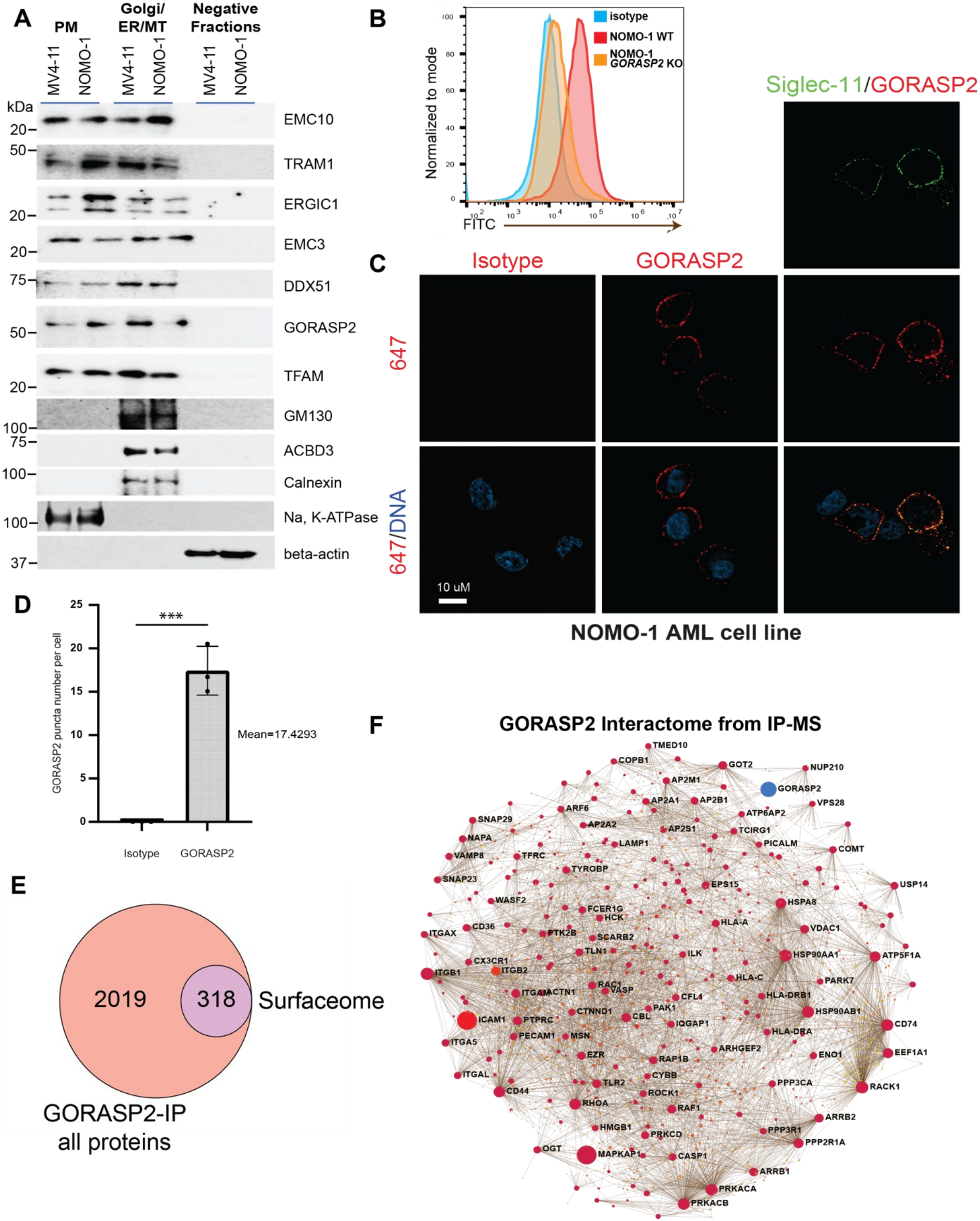
GORASP2 localizes to the plasma membrane and engages a surface-associated interaction network in AML. (**A**) Subcellular fractionation and immunoblotting of MV4-11 and NOMO1 cells demonstrating enrichment of putative non-canonical surface proteins (ECM10, TRAM1, ERGIC1, EMC3, DDX51, GORASP2, TFAM) in plasma membrane fractions relative to Golgi/ER and negative fractions. Established compartment markers (GM130, ACBD3, Calnexin, Na-K channel, and β-actin) serve as controls. Representative of n=2 biological replicates. (**B**) Flow cytometric analysis of cell surface GORASP2 (csGORASP2) staining in NOMO-1 wild-type and CRISPR-Cas9 *GORASP2* knockout cells. Representative of n=3 technical replicates. (**C**) Super-resolution microscopy of fixed, non-permeabilized OCI-AML3 cells stained with anti-GORASP2 antibody. GORASP2 localizes to the cell surface in a punctate pattern and shows strong spatial overlap with the surface marker Siglec-11. Representative of n=2 biological replicates. (**D**) Quantification of surface-localized GORASP2 puncta per cell by super-resolution microscopy following non-permeabilizing antibody staining. Discrete plasma membrane-associated puncta were detected and quantified on a per-cell basis using uniform analysis parameters. Each dot represents one cell; bars indicate mean ± SEM. \*\*\**p*<0.005 by two-sided *t*-test. (**E**) Overlap between proteins identified by endogenous GORASP2 co-immunoprecipitation and the experimentally defined AML surfaceome. (**F**) Network representation of surface proteins overlapping with the GORASP2 interactome. Nodes represent proteins and edges indicate reported interactions.

Probing GORASP2 as a lead example, we performed additional validation. We knocked out *GORASP2* using CRISPR-Cas9 in Nomo-1 cells and observed that surface signal by flow cytometry was largely abrogated (**Fig. 4B**). We used our previously published methods(14) to perform super-resolution microscopy on fixed but not permeabilized OCI-AML3 and MV4-11 cells stained with anti-GORASP2 antibody. We found clear localization of GORASP2 to the cell surface in a prominent punctate pattern of staining, with strong co-localization of signal with the Siglec-11 ligands(26) (**Fig. 4C-D, Supplementary Fig. 4A**). This finding is reminiscent of our prior work on RBP localization on other non-AML cell line models(14), and suggests that non-RBPs such as GORASP2 may also be a component of our previously identified surface protein micro-clusters.

Given widespread transcript expression of *GORASP2* across tissues (**Supplementary Fig. 4B**), we further evaluated GORASP2 surface expression across a panel of non-hematopoietic or solid tumor cell lines. We found no evidence of GORASP2 surface expression in these models (**Supplementary Fig. 4C**), supporting AML-specific surface localization of this protein.

To further define the molecular context underlying GORASP2 in AML, we performed co-immunoprecipitation of endogenous GORASP2 followed by shotgun mass spectrometry in THP-1, NOMO-1 and MV411 cells, identifying 2,019 interacting proteins. Confirming assay specificity, our results included the majority of known Golgi-localized GORASP2 partners such as GOLGA2, RAB1A/2A, and TMED family proteins(27,28) (**Fig. 4E, Supplementary Fig. 4D**). Integration of this GORASP2 interactome with our experimentally defined primary AML surfaceome revealed an overlap of 318 putative surface proteins, including both canonical and non-canonical annotations (**Supplementary Table 4**). Network analysis of these proteins revealed limited previously annotated connectivity (**Fig. 4F**). Together, these results suggest that GORASP2 may reside within a previously unexplored surface-associated protein network in AML.

We next sought to further characterize the mechanism of GORASP2 surface localization. One of the best-characterized non-canonical surface proteins in AML is HSP70, which is known to be preferentially trafficked to the cell surface under the context of endoplasmic reticulum (ER) stress(29). Treatment with ER stress inducers tunicamycin or 2-deoxy-D-glucose increased surface HSP70 as expected, but did not drive increased GORASP2 surface trafficking (**Supplementary Fig. 5A-B**). One recent study of epithelial-derived tumor cell lines suggested that non-canonical surface proteins are primarily tethered to the cell surface via interactions with negatively charged heparan sulfates(30). To test whether this mechanism was relevant for GORASP2, we treated AML cells with the same doses of heparinase II and III as used in the prior study(30). However, we observed only a modest reduction in surface GORASP2 staining, while, as expected, the control surface protein CD45 was unchanged (**Supplementary Fig. 5C**). To search for alternate mechanisms, we noted that GORASP2 was one of the rare non-canonical surface proteins that carried a predicted N-myristoylation motif (**Fig. 2K**). This observation led us to test whether our recently-published mechanism of autophagolysosomal exocytosis(13) could be in play for non-canonical surface display of GORASP2. Indeed, among several small molecules tested that could impact protein trafficking, the N-myristoyltransferase inhibitor IMP-1088 most potently reduced surface GORASP2 (**Supplementary Fig. 5D**). Importantly, we validated using whole cell shotgun proteomics that IMP-1088 did not lead to any change in total GORASP2 abundance (**Supplementary Fig. 5E-F)**, supporting an effect on surface localization rather than overall expression.

### Photocatalytic proximity labeling supports a similar “neighborhood” for non-canonical GORASP2 and canonical surface antigens CD209 and active ITGB2

To further focus on the potential surface protein “neighborhood” for GORASP2, we used the recently-described MultiMap technology(31). MultiMap takes advantage of Eosin Y labeling of an antibody against a target antigen to spur photocatalyzed deposition of covalently-linked biotin on neighboring proteins(31). Given a smaller labeling radius, this technology has been shown to carry advantages in identifying direct binding partners of surface proteins compared to more commonly-used approaches of BioID or APEX2(32,33). Furthermore, MultiMap does not require genetic engineering and overexpression of a fusion protein. Instead, we used lysine-based chemistry to selectively conjugate Eosin Y to a recombinant GORASP2 antibody clone, thereby enabling proximity labeling of endogenous antigen (**Fig. 5A**, **Supplementary Fig. 6A-E**). We then incubated this labeled antibody with Nomo-1, MV4-11, and THP-1 AML cells. As canonical surface antigen comparators, we also labeled antibodies with Eosin Y against CD209(34) and the active conformation of integrin beta-2 (aITGB2)(35). The latter antigen was included as we recently validated aITGB2 as a promising AML immunotherapy target(35).

**Figure 5.**
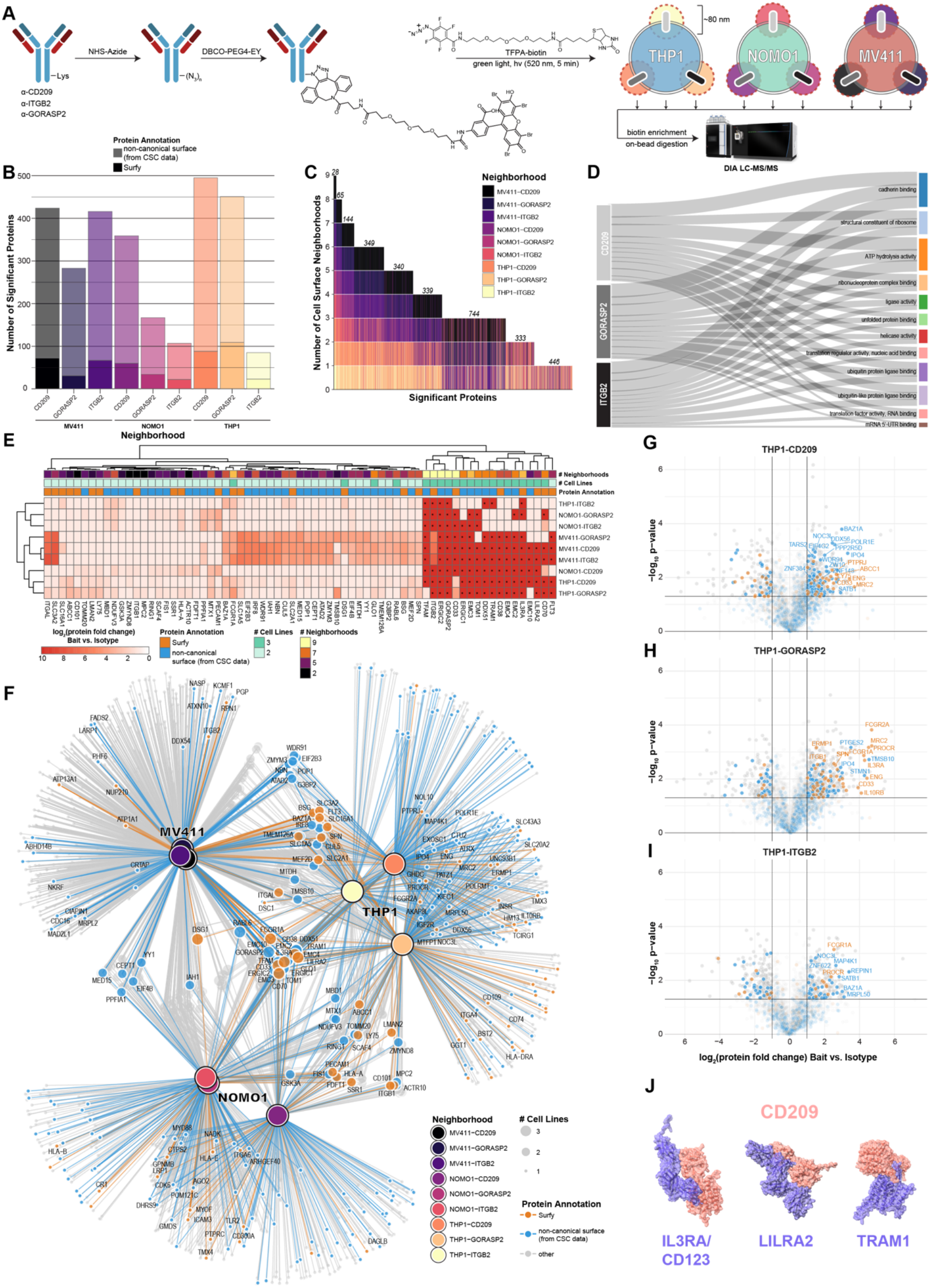
Non-canonical membrane proteins form conserved molecular neighborhoods within the AML surfaceome. (**A**) Antibody-directed photocatalytic proximity labeling for mapping AML surface molecular neighborhoods. Antibodies against CD209, ITGB2, GORASP2 were chemically modified via NHS-azide chemistry and conjugated to a DBCO-PEG4-Eosin Y photocatalyst. The antibody conjugates were bound to live AML cells (THP-1, NOMO-1, or MV4-11) and incubated with TFPA-biotin. Upon brief green-light illumination (520 nm, 5 min), Eosin Y generates short-lived reactive species that biotinylate proteins within a spatially confined radius of approximately 80 nm from the antibody-bound epitope and selectively captures membrane-proximal molecular neighborhoods while minimizing diffusion-driven labeling of distal cellular compartments. Biotinylated proteins were enriched, digested on-bead, and analyzed by Data Independent Acquisition LC-MS/MS. (**B**) Bar plot showing the number of significant proteins identified across various bait-cell line (n=3, condition=9) combinations as compared to the isotype control. (**C**) Neighborhood recurrence across significant proteins (|log₂ fold change| > 1.5, nominal *p* < 0.05), showing the number of distinct surface neighborhoods. (**D**) Functional enrichment of bait-proximal proteomes reveals both shared and bait-specific functional components across surface neighborhoods via Sankey representation. (**E**) Heatmap illustrating overlap of significant proteins across nine neighborhoods, with conserved clusters detected across multiple conditions. Rows denote bait-cell line combinations and columns represent proteins significantly enriched in at least one neighborhood relative to isotype controls. Color indicates log₂ fold change (bait vs. isotype) and “*” denote statistically significant enrichment (|log₂FC| > 1.5, nominal *p* < 0.05). Proteins and neighborhoods were hierarchically clustered. Top annotation bars indicate the number of neighborhoods (out of 9) and cell lines (out of 3) in which each protein was significantly enriched. (**F**) Network representation of protein-neighborhood associations across various conditions. Nodes represent individual bait-cell line neighborhoods (CD209, aITGB2, or GORASP2 in THP-1, NOMO-1, and MV4-11) and proteins significantly enriched within those neighborhoods relative to isotype controls. Edges indicate significant enrichment of a protein in a given neighborhood (|log₂ fold change| > 1.5, nominal *p* < 0.05). Node positioning reflects overall similarity in protein composition between neighborhoods rather than direct protein-protein interaction distances. (**G-I**) Volcano plots showing significantly enriched proteins in the proximity labeling experiments performed in THP-1 cells using antibodies against CD209, GORASP2, and aITGB2. Proteins meeting significance criteria (|log₂ fold change| > 1.5 and nominal *p* < 0.05) are highlighted. Canonical surface proteins are shown in orange, while non-canonical surface proteins identified by CSC profiling are shown in blue. (**J**) Structural model of predicted protein-protein interfaces within the CD209 neighborhood. IL3RA(CD123), LILRA2, and TRAM1 are top ranked putative interaction partners, based on Chai-1 scoring and calculated buried surface area, among the highest confidence MultiMap-identified interactors (proteins with “*”, Fig. 5E).

After incubation of each cell line with each antibody, we added the aryl azide-based labeling agent, exposed cells to green light (520 nm) illumination, and then enriched biotinylated proteins for mass spectrometry. Aggregated data found a range of 96-482 potential interactors for any given antibody and cell line combination tested (**Fig. 5B**). Across conditions approximately 35-45% of identified interactors were high-confidence canonical membrane proteins based on annotation in the Surfy and SwissProt plasma membrane database(36,37) (**Fig. 5B**). The remaining significant proteins in each condition stand as potential non-canonical membrane protein interactors.

To evaluate the similarity between neighborhoods, we examined the frequency of protein identification across the cell lines. A highly conserved cluster of 28 proteins was significantly enriched in all nine cellular conditions, while 65 proteins were identified in eight and 144 proteins in seven neighborhoods (**Fig. 5C**). While each bait-cell line pair identified unique surface features, these data together establish that a substantial component of protein neighborhoods is conserved across the surface architecture in AML (**Table S5**). The aryl azide biotin probe used here can reveal both direct and indirect interactors of each evaluated protein. Cadherin binding, structural constituent of ribosome, ribonucleoprotein complex binding, and ATP hydrolysis activity were identified as prominent yet shared functional categories across the baits and cell lines (**Fig. 5D**). Hierarchical clustering of the top recurrent neighborhood components across baits and cell lines identified an important set of non-canonical membrane proteins that were reproducibly enriched in at least seven neighborhoods (**Fig. 5E**). These highly enriched proteins include GORASP2, ERGIC1, ERGIC2, EMC2, EMC4, TRAM1, TFAM, and DDX5. These proteins co-clustered alongside known AML surface targets CD33, CD38, CD123/IL3RA, and FLT3, highlighting canonical markers and the novel non-canonical targets potentially localized in proximity on the AML surface (**Fig. 5E**).

To depict the landscape of discrete and share proteins across surface neighborhoods, we generated a protein-protein network linking each bait-cell line pair (i.e. neighborhood) to proteins significantly enriched in that neighborhood (**Fig. 5F**). As expected, a majority of identified surface proteins were uniquely assigned to individual neighborhoods. However, a subset of canonical and non-canonical membrane proteins repeatedly appeared as shared neighbors across conditions, revealing a conserved molecular surfaceome. Volcano plots illustrate the enriched molecular features proximal to CD209, GORASP2, and aITGB2 on the surface of AML cells (**Fig. 5G-I, Supplementary Fig. 6F**), and specifically highlight the presence of both surface-annotated (orange) and non-annotated (blue) proteins in these datasets. To elucidate possible direct interactors, we employed the extracellular domain of CD209 to perform computational structural modeling. We took advantage of the Chai-1 platform, which shows improved performance for interaction modeling over AlphaFold-based approaches(38). After ranking all highest confidence interactors from MultiMap (those with “*” in Fig. 5E) by modeled buried surface area and Chai-1 interaction scoring, we found that IL3RA(CD123), LILRA2, and TRAM1 appeared most likely to form direct interfaces with CD209 (**Fig. 5J**). Intriguingly, when incorporating all potential interactors from MultiMap data in Chai-1 structural modeling, numerous non-canonical membrane proteins were also ranked as top candidates for direct CD209 interactors (**Supplementary Fig. 6G**). Together, these findings highlight that non-canonical along with canonical surface proteins form an important structural hub at the AML cell surface.

### Therapeutically targeting CD209 with a potent antibody-drug conjugate

We next sought to leverage our surfaceome observations to generate new therapeutic options for AML. While CD209 has never previously been identified as a therapeutic target in AML, it has been proposed as a means to stimulate dendritic cells for vaccination(39). We therefore took advantage of the sequence of a fully human monoclonal antibody to CD209(34). We recombinantly expressed this full-length IgG1 against CD209 (“CD209 mAb”) and confirmed high yield, stability, and antigen binding (**Fig. 6A, Supplementary Fig. 7A-C**). As an initial test of therapeutic potential, we incubated unlabeled CD209 mAb with an anti-human Fc secondary antibody pre-conjugated with the cytotoxic agent monomethyl auristatin E (MMAE) (**Fig. 6B)**. Encouragingly, we found that this “secondary (2°) ADC” showed low-nanomolar EC_50_ across CD209-positive AML cell lines, with significant killing compared to a non-targeting IgG-MMAE conjugate, and no efficacy versus CD209-negative non-AML cell lines (**Fig. 6C-G, Supplementary Table 6**). We then moved forward with direct conjugation of MMAE to AB209 using thiol-based chemistry (“ADC209”). For ADC209 we confirmed by mass spectrometry successful conjugation and no impact on CD209 binding (**Supplementary Fig. 7B-E**). We found strong in vitro cytotoxicity of ADC209 with low nanomolar EC_50_ across multiple AML cell lines, with no impact to CD209-negative non-AML models (**Fig. 6C-H, Supplementary Table 6**). Given these findings, we moved into a Nomo-1 xenograft model in NSG mice as an initial in vivo model of AML. 7 days after intravenous tumor implantation, we dosed mice intraperitoneally once a week for three weeks with either 4 mg/kg (“D1”) or 8 mg/kg (“D2”) of ADC209, 8 mg/kg of non-targeting IgG MMAE ADC, or saline (**Fig. 6I**). Both tumor burden (as quantified by bioluminescence imaging) and survival were markedly improved at either dose of ADC209 compared to non-targeting ADC or saline (*p*<0.005 by log-rank test) (**Fig. 6J-K**). Indeed, we observed long-term tumor control in the majority of the ADC209-treated mice, without any evidence of significant body weight loss as a measure of toxicity (**Fig. 6L, Supplementary Table 6**). Only 2 of 6 mice in D1 and 1 of 6 mice in D2 developed tumor relapse, all at >80 days post-tumor implant. Flow cytometric analysis of marrow from the D2 relapsed mouse revealed unchanged CD209 surface expression on AML tumor (**Fig. 6M**). We further evaluated the ex vivo potency of ADC209 against primary AML tumors (**Fig. Supplementary Fig. 8A**). We saw anti-tumor effects of ADC209 in all primary samples compared to non-targeting IgG-MMAE conjugate, with some correlation of efficacy with surface CD209 expression (**Supplementary Fig. 8B-E**). These initial results support the potential for ADC209 as a new therapeutic option in AML.

**Figure 6.**
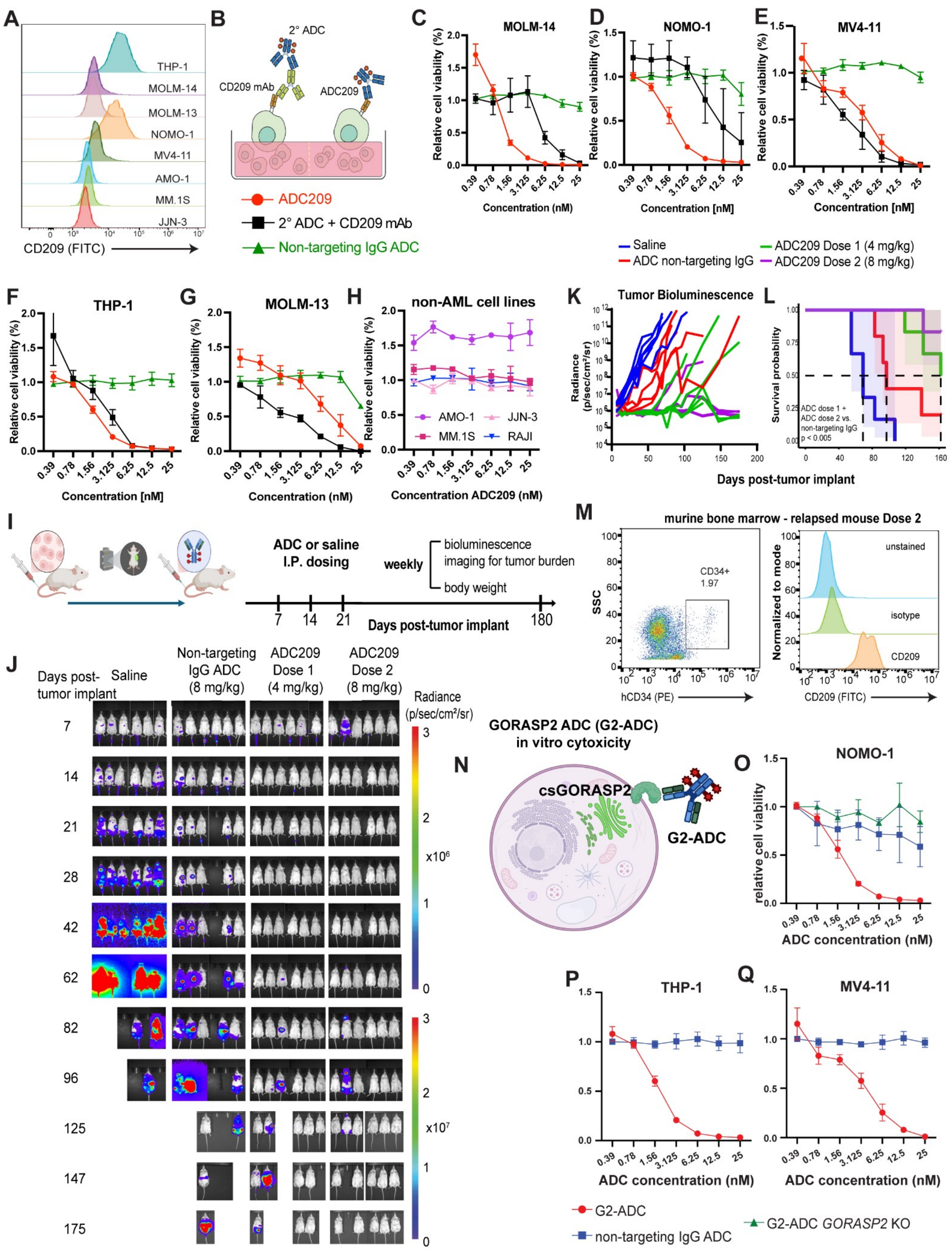
CD209-targeted ADC demonstrates potent and selective cytotoxicity in AML. (**A**) Flow cytometry histograms showing CD209 surface expression across AML cell lines (THP-1, MOLM14, MOLM13, NOMO-1, MV4-11) and non-AML cell lines (AMO1, MM1.S, and JJN3). (**B**) Schematic of the in vitro cytotoxicity assay design used to evaluate CD209-targeting antibody-drug conjugates (ADCs), including primary CD209 ADC (ADC209) and secondary ADC targeting CD209. (**C-G**) In vitro cytotoxicity of ADC209 and the secondary ADC across AML cell lines (NOMO1, THP1, MV4-11, MOLM-13, MOLM-14), measured by luminescence after 96 hours of treatment. n=4 technical replicates. (**H**) ADC209 treatment in CD209-negative control cell lines (AMO1, MM1S, JJN3, RAJI). n=4 technical replicates. (**I**) Schematic of the in vivo AML xenograft study design, including tumor implantation, ADC dosing, and longitudinal monitoring. (**J**) Longitudinal bioluminescence imaging (BLI) of AML xenografts following intraperitoneal (I.P.) treatment with saline, non-targeting IgG ADC (8 mg/kg), or CD209-directed ADC (4 mg/kg, Dose 1; or 8 mg/kg, Dose 2). Luciferase positive NOMO-1 xenografts (*n*=6 per group) were imaged weekly. Pseudo color denotes radiance (photons/sec/cm²/sr). (**L**) Kaplan-Meier survival curves of Nomo-1 xenograft mice. Survival differences across groups were assessed by log-rank test (*p*<0.005 for D1 and D2 vs. both isotype and saline). (**M**) Flow cytometric evaluation of leukemic burden and CD209 expression after relapse in Dose 2 ADC209-treated mouse. (**N**) Schematic illustrating proof-of-principle targeting of cell-surface-accessible GORASP2 (csGORASP2) using a GORASP2-directed antibody conjugated to monomethyl auristatin E (G2-ADC). (**O-Q**) In vitro cytotoxicity of the GORASP2-targeting GO-ADC in AML cell lines (THP-1, NOMO-1, MV4-11), measured by luminescence after 96 hours of treatment. Isotype IgG ADC and GORASP2-knockout (G2-KO) cells are shown as controls. n=4 technical replicates.

### Proof of principle therapy against GORASP2 as a non-canonical surface target in AML

Finally, we explored whether we could therapeutically target GORASP2, setting the stage for more broadly targeting the non-canonical surfaceome in AML. We isolated by Protein A purification a commercially-available monoclonal antibody (Proteintech, 242700C11), characterized to bind GORASP2 at the same epitope(40) as the clone used for our flow cytometry assays (1C9A3), and used lysine-based chemistry for MMAE conjugation. In in vitro cytotoxicity assays, we were highly encouraged to find low nanomolar potency of our GORASP2-targeting ADC against multiple AML cell lines, but minimal potency of this ADC to *GORASP2* knockout cells as well as minimal effect of a non-targeting IgG ADC control (**Fig. 6N-Q, Supplementary Table 7**). While additional antibody discovery efforts are certainly required to develop a translatable ADC, these findings, combined with our target validation above, support GORASP2 as a clinically actionable, highly AML-specific immunotherapy target.

## Discussion

While surface antigen targeting immunotherapies have shown substantial clinical efficacy in B-cell cancers and multiple myeloma, successful application of these approaches to AML has been much more limited. While numerous factors may impact this lack of efficacy, a well-acknowledged challenge is lack of AML-specific surface antigens(41). Our study aims to address this gap through a comprehensive study of the primary AML surfaceome. We delineate not only annotated surface antigens with high specificity for AML, identifying CD209 as a promising therapeutic target, but further probe the unexpected localization of typically intracellular proteins to the AML cell surface. We focus on the Golgi-annotated protein GORASP2/GRASP55 as an exemplar of a previously unrecognized immunotherapeutic target for AML. Our results suggest that numerous normally intracellular proteins may be aberrantly displayed on the surface of primary AML tumors. These proteins could serve not only as highly tumor-specific AML targets, addressing a major clinical need, but also reveal a nidus of unexplored cancer biology.

These findings emphasize current limitations of the “surfaceome” field, where bioinformatic filtering for annotated surface proteins is often a starting point for immunotherapeutic target discovery. For example, essentially all transcriptome-based campaigns for novel surface targets (whether based on bulk(42) or single-cell(6) data) include such an initial filter. The non-canonical surfaceome could never be revealed through such RNA-based methodology. Our findings thus support the critical role of unbiased mass spectrometry-based proteomics in being able to uncover these unexpected localization dynamics. However, even the surface proteomics field typically uses such filters as a starting point for analysis, considering non-annotated membrane proteins “background” or “junk” to be discarded. For example, to our knowledge there is one prior reported study of surface proteomics incorporating primary AML samples as a discovery set^37^, while another large scale study performed surfaceome discovery on AML cell lines with validation on primary samples^5^. However, these prior works solely focused on canonical surface antigens in their target discovery efforts, and further did not identify CD209 as a promising canonical surface target.

Our broader analysis here of the non-canonical surfaceome was inspired by focused studies of the splicing factor U5-snRNP200(16) and the RNA-binding protein NPM1(15) as unexpected surface-localized antigens in AML. While these certainly stand as promising targets, these antigens also showed high expression on mature myeloid cells and/or other mature hematopoietic cells, potentially still leading to concerns of “on-target, off-tumor” toxicity. Our results with GORASP2 suggest that there may be many other members of the non-canonical surfaceome that are even more specific for AML tumors with minimal expression on both hematopoietic progenitors and mature myeloid cells.

Furthermore, our prior studies in cell line models revealed that numerous RNA-binding proteins (RBPs) are displayed on the cell surface and form biologically relevant microclusters(14), while aberrant exocytosis mechanisms in tumors may lead to surface display of N-myristoylated proteins typically located on the inner leaflet of the plasma membrane(13). The results here reveal that while the non-canonical surfaceome in AML appears strongly enriched in RBPs, it may in fact be predominantly populated by non-RBPs with diverse biological functions. While N-myristoylated proteins only comprise a small fraction of the non-canonical surfaceome, based on our pharmacologic studies the promising therapeutic target GORASP2 appears to be primarily governed by the recently-described mechanism of autophagolysosomal exocytosis(13). Our bioinformatic analyses and photocatalytic proximity labeling approaches reveal that there do not appear to be clear sequence rules defining this unexpected surface localization. Identifying the biological mechanisms that more broadly drive aberrant surface trafficking in AML will be an important area of future investigation.

It is important to note relevant limitations of our studies. By using two methods of cell surface protein labeling on AML tumors and removing proteins detected in remission samples as well as background bead binding, we have identified a set of 1402 proteins that we believe to be enriched in non-canonical AML surface proteins. While we have successfully validated a subset of these as truly localized to the plasma membrane, we acknowledge that many of the proteins in this set may still be technical artifacts. This limitation may be enhanced by our initial proteomic analysis of cryopreserved AML samples. While we used cryopreserved specimens to simultaneously process a large and diverse sample cohort, compared to more limited and sporadic availability of fresh samples, these cryopreserved specimens may be more likely to have compromised plasma membranes and drive artifactual intracellular protein labeling under current surface proteomic methodologies. Therefore, while our initial investigation of fresh samples provides some information for further establishing confidence, additional validation of even more targets will be needed to more clearly delineate the limits of the non-canonical surfaceome.

In terms of the ADCs described here, significantly more preclinical validation and therapeutic optimization will be required to create clinically translatable therapies. For example, the characterized expression of CD209 on some dendritic cell subtypes will need to be more thoroughly evaluated for acceptable therapeutic index. Furthermore, we acknowledge that CD209 and GORASP2 do not appear expressed on all AML tumors, and therefore targeting ADCs will only be applicable to some patients. For GORASP2, further investigation will be required to investigate whether autophagolysosomal exocytosis could be active in some normal tissues, leading to on target, off tumor toxicity. Overall, the findings here may apply broadly to cancer biology and discovery of novel immunotherapeutic targets across cancers.

## Supporting information

All

## Author Contributions

A.B. and A.P.W. designed the study. A.B. performed experiments and analyzed data. S.C., B.P.E., K.K., and B.G. assisted with flow cytometry validation and analysis. J.A assisted with the small molecule perturbation assays. T.P.C. performed the Multimap proximity labeling experiments and mass spectrometry analysis. P.C. conducted confocal microscopy and analyzed GORASP2 surface localization. A.K. and S.P. assisted with proteomics sample processing, method optimization, and data interpretation. V.K. and A.S. performed bioinformatic and structural modeling analyses. A.P., A.H., and S.M. designed and analyzed cellular fractionation and immunoblot experiments. S.W. and S.G. contributed to antibody engineering and validation. R.B. assisted with ADC conjugation and mass spectrometry validation. R.D. and M.A.T.W. conducted HPA bioinformatic analyses and Chai-1 interaction predictions. D.K. performed splicing analysis. H.J., C.K., A.K., and S.R. assisted with ADC cytotoxicity and biochemical assays. J.W. and N.L. supported tissue bank sample recruitment and maintenance. V.S. led animal studies. H.G. performed single-cell and bulk RNA-seq analyses. A.C.L. provided primary samples and, together with B.J.H., contributed to AML genotype interpretation; B.J.H. also assisted with bioinformatic analyses. K.L. and J.M.L.O. contributed to ADC development and validation. J.A.W. supervised proximity proteomics and antibody engineering. R.A.F. supervised non-canonical surfaceomics experiments and interpreted mass spectrometry data. A.P.W. acquire funds and supervised the study. A.B. and A.P.W. wrote the manuscript, and all authors reviewed and approved the final manuscript.

## Acknowledgements

The authors thank ImmuneBridge for generously providing human hematopoietic stem and progenitor cells (HSPCs) used as non-malignant comparators. We thank UCSF patients and their families for contributing biological specimens for research purposes. We also thank Dr. Daniel Waller, Dr. Lipsa Panda, and Dr. Hector Huang for thoughtful discussions, critical insights, and constructive suggestions that helped shape the experimental design and interpretation of results. This work was supported by NIH grants R01CA297845 and R01CA290875 (to A.P.W.), R01ES037423 (to R.A.F.), and R01HL153915 (to A.H.). A.B. is supported by a post-doctoral fellowship from Blood Cancer United. T.M.P.C. is supported by an NIH/NCI Postdoctoral Fellowship (F32CA298768). Murine studies were performed at the Preclinical Therapeutic Core Facility of UCSF Helen Diller Family Comprehensive Cancer Center, directed by V.S. and supported by NIH grant P30CA082103.

## METHODS

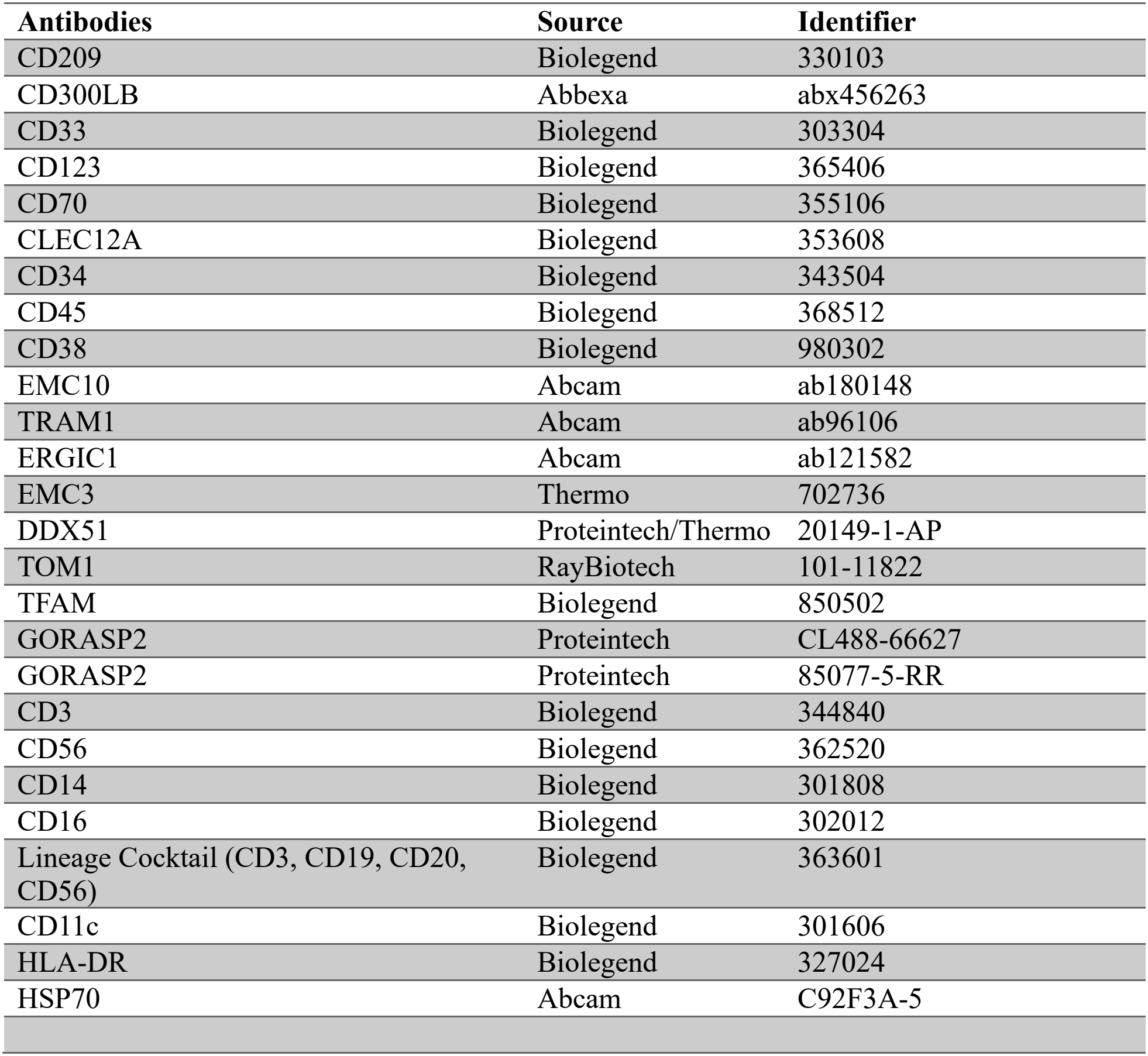

### Cell lines and Primary AML samples

We used a panel of human AML and several non-AML cell line models for discovery, validation, and mechanistic experiments, including the AML lines THP-1, MV4-11, NOMO-1, MOLM-13, MOLM-14, and OCI-AML3, the multiple myeloma lines MM1.S, AMO-1, and JJN-3, and the B-cell lymphoma line RAJI, the immortalized bone marrow stromal cell line HS-5, as indicated. Cell lines were cultured under recommended conditions, routinely tested for mycoplasma, and verified by supplier authentication or STR profiling. Primary AML samples were obtained as viably cryopreserved specimens (viability >90%) from bone marrow or peripheral blood of adult patients as per supplementary table 1. The discovery cohort included 73 samples, comprising 31 newly diagnosed (AML-Dx), 26 relapsed after at least one line of therapy (AML-Rel), and 16 remission (AML-Rem) samples. An independent validation cohort of 31 additional samples was analyzed, with four samples overlapping the discovery set. The samples were obtained through the UCSF Hematologic Malignancies Tissue Bank (HMTB) under UCSF institutional review board-approved protocols, with informed consent obtained from patients and in accordance with the Declaration of Helsinki. Clinical details of primary samples analyzed are described in **Table S1**.

### Cell surface protein labeling

Primary AML samples were labelled with complementary glycan or amine-directed cell surface biotinylation to enable comprehensive surfaceome profiling. For glycan-directed labeling, 1-5×10^6^ viable cells were washed with pre-chilled D-PBS and oxidized with 1.6 mM sodium metaperiodate for 20 min at 4°C to generate aldehyde groups on terminal glycans, followed by derivatization with 1 mM biocytin hydrazide and 10 mM aniline for 60 min at 4 °C. In parallel, for the noted subset of samples amine-directed labeling was performed using sulfo-NHS-LC-LC-biotin (0.5 mg/mL in PBS, pH 8.0) for 30 min at 4 °C, followed by quenching with 50 mM Tris-HCl (pH 8.0) and identical enrichment and digestion steps. Biotin labelled cells were washed three times with D-PBS, then 500 µL of 2× radioimmunoprecipitation assay (RIPA) buffer (Millipore Sigma, 20-188) with 1× Halt protease inhibitors (Thermo Fisher Scientific, 1861280) and 1.25 mM EDTA (Invitrogen, 15575-038) were added. Cells were lysed by sonication, and the lysates were centrifuged at 17,000×g at 4 °C for 10 min to obtain the clarified lysate containing the cell surface proteins. Clarified lysate was mixed with 100 μL of NeutrAvidin agarose resin (Thermo Fisher Scientific, 29204) and incubated at 4 °C for 2 h on an end-over-end rotator. NeutrAvidin beads with captured biotinylated surface proteins were washed in columns attached to a vacuum manifold to remove unbound proteins using 5 mL of 1× RIPA + 1 mM EDTA, followed by 5 mL of PBS + 1 M NaCl, and lastly 5 mL of 50 mM ammonium bicarbonate (ABC) + 2 M urea (VWR, M123) buffer. Washed beads were resuspended in digestion buffer (PreOmics, P.O.00027) with added trypsin protease to perform simultaneous disulfide reduction, alkylation of cysteine residues, and on-bead peptide digestion for 90 min at 37 °C and 700 rpm shaking. The beads were further collected and washed twice with D-PBS following resuspension in 50mM ABC with PNGaseF (Promega, V4831) for glycopeptide enrichment. The peptide mixture was desalted, eluted, and completely dried in a vacuum concentrator (Labconco, 7810010). Dried peptides were resuspended in 2% acetonitrile (ACN) and 0.1% formic acid. Peptide concentration was measured using Protein205A on a Nanodrop (Thermo Fisher Scientific), and the peptide concentration was adjusted to 0.1 μg/μL for mass spectrometry runs.

### Liquid chromatography and mass spectrometry analysis

Mass spectrometry analysis was performed using a timsTOF Pro2 instrument (Bruker Daltonics) coupled to a nano Elute UHPLC system. Peptides were separated on a 150 µm × 25 cm C18 column (1.5 µm particle size, Bruker) at 50°C, with mobile phases comprising 0.1% formic acid in water (solvent A) and 0.1% formic acid in acetonitrile (solvent B). A 90-minute gradient was employed at a flow rate of 300 nL/min: 2% solvent B for 5 minutes, followed by a linear increase to 30% solvent B over 60 minutes, followed by column equilibration and washing. The timsTOF Pro2 was operated in parallel accumulation-serial fragmentation (DDPASEF) mode using data-dependent acquisition settings. The MS scan range was considered from 100-1700 m/z in positive polarity with isolation widths of 25 Da. The TIMS setting was kept in custom ion mobility mode with 1/K0 starting at 0.7 V.s/cm2 to end at 1.3 V.s/cm2, with a frame cycle of 1.2 s, incorporating 120 ms ion accumulation per frame(43). On average, 12 PASEF scans were acquired per duty cycle. The raw LFQ spectral spectra were analyzed using MSfragger tool in fragpipe(44). The data were searched against the Surfy, SwissProt or Uniprot human databases. Trypsin was specified as the protease, allowing for up to one missed cleavage. Methionine oxidation and N-terminal acetylation were set as variable modifications, while cysteine carbamidomethylation was fixed. Cell surface capture data for fresh AML samples (n=6) were searched using a +0.984 Da mass shift on asparagine to identify PNGaseF mediated deamidation at N-glycosylation sites. Default settings for precursor charge states and ion types were used for protein quantification. The LFQ intensities were median normalized and subsequently log-transformed. Differential expression of proteins was assessed using Welch’s t-test, with significance defined by a p-value < 0.05 and a group specific log2 FC was used to identify the significant proteins(45).

### Multi-gene single-cell expression analysis from HPA scRNAseq data

To summarize expression at the level of Human Protein Atlas (HPA) cell-type groups, we compiled single-cell expression values by computing the mean expression across all annotated cell types within each group. Mean aggregation was chosen to emphasize broad, lineage-level expression and to reduce sensitivity to subtype-specific outliers that can dominate max-based summaries. For visualization, group-level expression values were log-transformed (log10[nCPM + 1]) and min-max scaled within each gene across all cell-type groups, yielding a relative expression score between 0 and 1 used for dot sizing. To quantify immune enrichment, we computed for each gene the fraction of blood and immune cell-type groups with detectable expression (mean nCPM > 0.2) and compared this to the corresponding fraction across non-immune groups. The immune enrichment score was defined as the log2 ratio of these fractions (with a pseudocount), such that higher scores indicate genes broadly detected across immune lineages while largely absent from other cell-type groups.

### Integrative functional and structural analysis of the non-canonical protein set

A curated list of 1,502 non-canonical proteins, including high-confidence AML-associated proteins and selected RNA-binding and splicing factors used as the starting dataset. Uniprot accession identifiers were compiled and protein annotations were retrieved from the Uniprot knowledgebase using the Uniprot REST API(37). Retrieved annotations included protein names, gene names, review status, organism, sequence length, subcellular localization, Pfam domain assignments, and Gene Ontology (GO) molecular function terms. All annotations were consolidated into a master dataset for downstream analyses. To characterize domain composition, Pfam annotations were integrated for all proteins. Pfam accessions were mapped to their corresponding functional family names, and domain occurrences were aggregated across the protein set to identify dominant functional categories. The most frequent domain categories were summarized and visualized to provide an overview of the functional landscape of the non-canonical protein set. To investigate functional modularity and multi-domain architecture, Pfam domain co-occurrence was analyzed across proteins. Proteins containing two or more Pfam categories were retained to focus on multidomain proteins. A binary presence matrix (proteins x Pfam categories) was constructed and used to compute a co-occurrence matrix describing the number of proteins sharing each pair of domain categories. Gene Ontology Molecular Function (GO:MF) annotations were used to examine relationships between protein localization and functional roles. A three-layer Sankey diagram was generated to visualize relationships between cellular compartments, proteins, and molecular functions. In addition, identify proteins with potential surface accessibility, multiple membrane-related features were integrated, including signal peptide prediction to identify proteins entering the secretory pathway, transmembrane helix prediction to identify integral membrane proteins, membrane-associated Pfam domains identified using keyword matching of domain family names and subcellular localization annotations indicating membrane, extracellular, or secreted proteins. To prioritize proteins likely to be surface accessible, a composite score was constructed by integrating the four membrane-associated features as described above and each feature was encoded as a binary variable and summed to generate a Surface Accessibility Score ranging from 0-4, where higher scores indicate stronger multi-evidence support for membrane or extracellular localization. Finally, structures of seven selected non-canonical proteins were predicted using the AlphaFold3 web server(46) visualized in ChimeraX(47). Domains and peptides identified through CSC were highlighted in the structural models.

### Characterization of neojunctions associated with non-canonical surfaceome

Bulk RNA-seq data for AML samples (n=16) were downloaded in FASTQ format(48). Similarly, bulk RNA-seq data for 9,166 normal tissue samples in FASTQ format were downloaded from the GTEx repository. Downstream analysis against normal tissue was specifically performed with blood samples in the GTEx cohort. Downloaded RNA-seq datasets were individually aligned using a STAR aligner-based processing pipeline. For cancer-specific splicing event characterization, we utilized SSNIP(25) that detected and quantified non-annotated, cancer-specific splicing events found across each corresponding patient sample. From the output files derived from STAR aligner in the previous step, alternative splicing events were quantified in detected junction counts in the corresponding sj.out.tab file. We removed splicing events detected in the GRCh37.87 GTF sj.out.tab (GENCODE v33) file to define non-annotated splicing junctions. Non-annotated splicing junctions that overlap non-mitochondrial, protein-coding genes identified in the previous step were retained for continued analytical processing. We removed all splicing junctions with fewer than 10 of their target spliced reads (count) or fewer than 20 total spliced reads (depth) over the whole cohort. Similarly to previous studies(49), we computed spliced frequency as the sum of the total number of target spliced reads divided by the collective sum of spliced reads from the target and canonical junctions. Splicing junctions with a read frequency greater than 1% were retained for downstream analyses. To characterize cancer-specific splicing events, otherwise known as NJs, we removed all junctions that were putatively expressed with the same parameters in more than 1% of GTEx normal samples.

### Characterization of N-myristoylation sites associated with the non-canonical surfaceome

Canonical protein sequences and corresponding records were retrieved from UniProt. Each sequence was screened for the PROSITE N-myristoylation motif (PS00008), applied to the N-terminus after removal of the initiator methionine to account for co-translational processing(50). In parallel, UniProt entries were parsed for annotations related to myristoylation or N-myristoyl modifications(37). Proteins were classified based on the presence of motif and/or annotation into four categories: motif-supported and annotated, annotated only, motif-only candidates, or no clear evidence. For visualization, an evidence score was assigned, with higher scores indicating agreement between sequence motif and UniProt annotation.

### Flow cytometry analysis of primary AML including assessment of membrane integrity

Primary AML samples were thawed rapidly, washed twice with prechilled PBS, and resuspended in FACS buffer (PBS containing 2% FBS and 2 mM EDTA) for surface marker validation. Approximately 0.5 × 10^6^ viable cells per condition were transferred into 15-mL conical tubes and blocked with 10 µL of Human TruStain FcX for 10 min at room temperature to prevent Fc receptor-mediated binding. Blocked cells were diluted to 3 mL with FACS buffer and divided into two equal aliquots for antibody and isotype control staining. For staining, 50 µL of each cell suspension was distributed into 96-well V-bottom plates and incubated with either directly fluorophore-conjugated primary antibodies or unconjugated antibodies followed by fluorochrome-conjugated secondary antibodies (goat anti-rabbit IgG-FITC or mouse anti-rabbit IgG-FITC, 1:2000 in FACS buffer). Samples were incubated for 20-30 min at 4 °C in the dark, washed twice with FACS buffer (500 × g, 5 min), and resuspended in 1× Annexin V binding buffer containing Annexin V and 7-AAD for live/dead discrimination. After a 15-min incubation at room temperature in the dark, cells were immediately analyzed on a CytoFLEX flow cytometer (Beckman Coulter). Compensation was performed using single-stained comp beads, and data were analyzed using standard gating strategies based on forward/side scatter, exclusion of 7-AAD⁺ dead cells, and comparison with matched isotype controls to quantify specific surface antigen expression(51).

### Analysis of LSC-enriched population in primary samples by flow cytometry

One day prior to thawing the primary AML samples, HS-5 cells (ATCC HS-5, CRL-3611) were plated in 6 well plates (GeneClone, 25100) at a density of 4e5 cells per well in 2.5 mLs of RPMI 1640 supplemented with 20% FBS, 100 U/mL penicillin/streptomycin, and 1X GlutaMax (hereafter, referred to RPMI-20). 24 hours later, frozen primary samples were thawed by transferring each sample into a 15 mL Falcon tube containing 10 mL of RPMI-20 supplemented with DNAseI (Gold Biotechnology, D-301-500) for a final concentration of 10ug/mL. These tubes were pre-warmed to 37 °C, and cells were gently added to avoid osmotic or thermal shock. Cell viability was assessed and samples were centrifuged at 100g for 10 minutes. Primary samples were resuspended in RPMI-20 at a concentration of 2e6 cells/mL. Cytokines interleukin 3 (IL-3), stem cell factor (SCF), and FMS-like tyrosine kinase 3 ligand (FLT3L) were added to each primary sample for a final concentration of 50ng/mL. 2.5 mL of each primary sample was added to the corresponding HS-5 well for a final primary cell concentration of 1e6/mL and final volume of 5 mLs. The plates were incubated at at 37 °C with 5% CO2. After 48 hours, primary AML cells were gently separated from the HS-5s and collected. Prior to centrifugation and resuspension, 1e5-5e5 cells were aliquoted out for flow cytometry analysis. For flow cytometry, cells were resuspended in 50 μl of FACS buffer (RPMI-1640 + 5% FBS + 2% BSA + 50ug/ml DNAseI) containing 5μL of human Fc Blocking reagent (Biolegend, 422302) and incubated at room temperature for 10 minutes. Cells were then stained with antibodies (see table above) and incubated for 30 minutes at 4°C and were washed three times with FACS buffer and resuspended in 150 uL FACS buffer prior to flow cytometry analysis. Flow cytometry analysis was performed on the CytoFLEX platform (Beckman Coulter), and data were analyzed using FlowJo_v10.10.0.

### CRISPR-Cas9 gene knockouts

CRISPR-Cas9 mediated knockout of GORASP2 in NOMO1 cells was performed using ribonucleoprotein (RNP) delivery. Recombinant Cas9 protein was complexed with either GORASP2-targeting or non-targeting scrambled sgRNA (Synthego) at a 1:2.5 molar ratio and incubated at 37 °C for 10-15 min. A total of 1 × 10⁶ cells were nucleofected using the SF Cell Line 4D-Nucleofector™ X Kit S and program DS-137 (Lonza), followed by recovery in complete medium. sgRNAs targeting GORASP2 were selected using the Brunello library and Synthego design tool; sequences used were: UAAAGACAAUGACACUCUUA, UAUCUAUAGCAGCAAAACAU,CAGUUAAUCCCCCGUCUUUG,CACAGUGAUUAUAUAAUUGG, and CAGUCACACCAAGUAACCUG. A non-targeting scrambled sgRNA provided by Synthego was used as a control.

### Cellular fractionation and immunoblot analysis

The Golgi apparatus was isolated from cells using the sucrose gradient method with the Golgi Isolation Kit (#GL0010; Sigma-Aldrich). The cell pellet was resuspended in 0.25 M sucrose (1 ml per 1 g of cells) and homogenized using six slow strokes of a PTFE pestle at 300 rpm, followed by centrifugation at 3,000 × g for 15 minutes. The supernatant was collected, and the sucrose concentration was adjusted to 1.25 M by adding 2.3 M sucrose. A sucrose gradient was prepared with layers of 1.8 M, 1.25 M (sample), 1.1 M, and 0.25 M sucrose from bottom to top, and centrifuged at 120,000 × g for 3 hours at 4°C. The Golgi-enriched fraction was collected from the 1.1 M/0.25 M interface. The endoplasmic reticulum was isolated by differential centrifugation and sucrose gradients, and plasma membrane was isolated from other cellular compartment by differential centrifugation. Isolated organelles were lysed in buffer containing 1% Triton X-100, 150 mM NaCl, 50 mM Tris-Cl (pH 7.5), and 1 mM EDTA. After centrifugation, supernatants were collected and total protein concentration was measured using a NanoDrop 2000c (Thermo Fisher Scientific). Protein samples were denatured in SDS sample buffer for 5 minutes at 95°C, separated on Mini-PROTEAN TGX gels (Bio-Rad) or SurePAGE Bis-Tris gels (GenScript), and transferred to nitrocellulose membranes (Genesee Scientific). Membranes were blocked with 5% nonfat milk or 3% BSA in 1× TBST for 1 hour at room temperature, then incubated overnight at 4°C with primary antibodies. Chemiluminescent signals were detected using SuperSignal West Dura substrate (Thermo Fisher Scientific) and imaged with an Odyssey Dlx Imaging System (LI-COR).

### Immunoprecipitation mass spectrometry of GORASP2

GORASP2 was immunoprecipitated from AML cell lines using Abcam IP kit (Abcam, ab206996). Briefly, cells were harvested, washed in chilled PBS, and lysed on ice in IP lysis buffer supplemented with protease inhibitors. Lysates were clarified by centrifugation at 12000g for 10 minutes at 4 °C, and protein concentration was normalized across conditions. Clarified lysates were incubated with anti-GORASP2 antibody with end-over-end rotation at 4 °C, followed by capture on Protein A/G beads. Beads were washed multiple times with cold wash buffers to remove nonspecific binders, and bound proteins were eluted LYSE (PreOmics, P.O.00027) for LC–MS/MS analysis.

### Confocal microscopy

AML cells were counted and gently washed twice by ice-cold FACS buffer (0.5% BSA (Sigma) in 1x PBS). 1 µg/mL of anti-GORASP2 antibody (Proteintech #10598-1-AP) or 1 µg/mL of rabbit IgG Isotype Control (Novus Biologicals #NBP2-24893) was precomplexed with 0.5 µg/mL of goat anti-Rabbit AF647 secondary antibody in FACS buffer for 45 minutes. Precomplexed antibodies were then incubated with cells for 45 minutes on ice. For co-staining of cell surface GORASP2 with Siglec-11, 1 µg/mL of recombinant human Siglec-11 (R&D Systems) was precomplexed with 0.5 µg/mL of donkey anti-human IgG AF488 (ImmunoResearch) secondary antibody in FACS buffer for 45 minutes, precomplexed Siglec-11 and GORASP2 were mixed well and then incubated with cells for 45 minutes on ice. After staining, cells were washed three times with ice-cold PBS and a fixation was performed with 4% formaldehyde for 15 minutes at room temperature in the dark. Nuclei were stained with 0.1 µg/mL DAPI in PBS. AML cells were applied to glass slides using a CytoSpin centrifuge (ThermoFisher Scientific) at 500x g for 5 minutes. Images were acquired using a LSM910 confocal microscope (Zeiss) equipped with a Plan-Apochromat 63x/1.4 Oil DIC objective. Images were taken using Zen2.1 software (Zeiss) and processed and quantified with Fiji (NIH)(15).

### Pharmacological inhibition studies

To assess the effects of cellular stress and disrupted ER-Golgi trafficking on this non-canonical surface protein expression, we treated THP-1 cells with tunicamycin (1 µg/mL)(52) (11089-65-9, MCE), brefeldin A (1.5 µg/mL)(53) (B7450, Thermo), or 2-deoxy-D-glucose (3 mM)(54) (D8375-5G, Millipore) for 24 hours. csGORASP2 and HSP70 were measured by flow cytometry using antibody clones noted above. To further investigate pathways involved in GORASP2 surface localization, independent cell cultures were treated with IMP-1088 (100 nM) (2059148-82-0, MCE), ATG7-IN-2 (2.5 µM) (2226227-75-2, MCE), bafilomycin A1 (10 nM) (88899-55-2, Millipore), or vacuolin-1 (2.5 µM) (351986-85-1, Millipore) for 72 hours as per our optimized doses(13). DMSO-treated cells served as vehicle controls. THP-1 cells were treated with heparinase II (P0736S) and heparinase III (P0737S) (NEB) at 2 U/mL for 15 min at 37°C(30). Following treatment, cells were thoroughly washed and resuspended in PBS containing 1% bovine serum albumin (BSA). Following treatment, cells were stained without permeabilization and analyzed by flow cytometry as described above. Mean fluorescence intensity was measured in live, single cells, with unstained cells used to assess background fluorescence. All experiments were performed in triplicate. For shotgun proteomics following IMP-1088 treatment, 5 million cells were treated for 72 hours and whole cell proteomics samples were performed in DIA mode as described above. The raw data were log transformed and Welch t-test is performed(45).

### Antibody conjugation with Eosin Y photocatalyst

In order to generate antibody-EY conjugates, different bioconjugation strategies were employed including NHS labeling and oxaziridine labeling. For NHS labeling, a 200 µl reaction mixture was prepared with final concentrations of 10 mM purified antibody and 50 mM Azidobutyric acid NHS ester (NHS-azide, Lumiprobe) along with 10 mM sodium bicarbonate in PBS. The reaction was incubated for 1 hr at 25°C before another portion of NHS-azide was added to reach a final concentration of 100 µM. The resulting mixture was allowed to react for an additional 1 hour at 25°C. The conjugate was purified using a 7 kDa Zeba Spin desalting column (Thermo Scientific). The resulting azide-conjugated antibodies were then incubated with 100 mM DBCO-PEG4-EY for 16 hours at 4 °C before purification with a 7 kDa Zeba Spin desalting column twice. Formation of the desired antibody-NHS-EY conjugates was confirmed by SDS-PAGE and UV-Vis spectrum scanning. Protein concentrations were calculated via SDS-PAGE gels. After characterization of protein concentration and antibody: EY ratio, the antibody-NHS-EY conjugates were flash frozen for future usage or used fresh within a week(31).

### Photocatalytic proximity labeling

NOMO1, THP-1, or MV-411 cells were incubated at 37°C in 5% CO2 to 80% confluency and washed three times with PBS before they were incubated with PBS with 0.04% EDTA (free of calcium, magnesium) to dissociate. Dissociated cells were collected and washed with 5 ml PBS three times before they were pelleted in 1.5 ml Eppendorf tubes and resuspended in cold PBS to 10 M cell/ml concentration. Antibody-NHS-EY conjugates were pre-chilled and added to the cells at 200 nM for 15 min at 4 °C before excess antibody-EY conjugates were removed by washing with 1 ml cold PBS twice. The antibody-bound cells were then resuspended in 1 ml cold PBS. Aryl-azide-biotin photo-probe (TFPA-biotin, Thermo Fisher Scientific) was added into the cell solution to reach a final concentration of 100 µM and mixed thoroughly before illumination with green LED (525 nm) for 10 min at 4 °C. Afterwards, cells were pelleted again and subjected to LC-MS/MS sample preparation.

### Molecular cloning and DNA vector construction for recombinant CD209 antibody expression

The genes encoding the heavy and light chains of the anti-CD209 IgG antibody were synthesised by Twist Bioscience (South San Francisco, CA, USA). The heavy chain gene fragment was cloned into a pcDNA-based mammalian expression vector downstream of the heavy chain secretion signal and fused to the human IgG1 Fc region using Gibson Assembly (NEB, E2611S) at the EcoRI and EcoNI restriction sites. The light chain gene fragment was cloned into a separate pcDNA-based mammalian expression vector downstream of the light chain secretion signal using Gibson Assembly at the EcoRI and AgeI restriction sites. The recombinant plasmid sequence was verified by DNA sequencing. The final construct was transformed into E. coli NEB 5-alpha competent cells and plasmid DNA was isolated using the QIAGEN Plasmid Plus Midi Kit (12943) for transfection into Expi293 cells.

### Monoclonal antibody transfection, expression, and purification

Expi293 cells were transfected at 3 million cells/mL density using the ExpiFectamine™ 293 Transfection Kit (ThermoFisher Scientific, A14524) following the manufacturer’s instructions. Five days post-transfection, the culture supernatant was harvested by centrifugation at 4000 rpm for 10 minutes and clarified by filtration through a 0.45 μm membrane. The pH was adjusted to 7.4 using PBS. The clarified supernatant was loaded onto a HiTrap Protein A affinity column (Cytiva, 17040201) and pre-equilibrated with PBS (pH 7.4). After washing the column with 5-column volume PBS, the bound protein was eluted with 0.1 M acetic acid. The eluate was immediately neutralized with 1M Tris buffer (pH 11) and subjected to buffer exchange into PBS (pH 7.4) using 10 kDa MWCO centrifugal filters (Amicon Ultra, UFC9010). Purified IgG proteins were aliquoted and flash-frozen for storage at −80 °C for long-term use. Protein samples were prepared in 2X SDS loading dye with DTT and analyzed by SDS-PAGE. Protein concentration was determined using absorbance at 280 nm (A280) on a NanoDrop spectrophotometer (Thermo).

### Biolayer interferometry (BLI) for protein-protein interaction analysis

His tagged recombinant CD209 protein for BLI analysis was purchased from Acrobiosystems. Biolayer interferometry (BLI) experiments were conducted using an Octet RED384 instrument (ForteBio, Sartorius). His-tagged CD209-ECD was immobilized on HIS1K biosensors (ForteBio) by dipping the sensors into a solution of the His-tagged protein until a binding signal of approximately 0.6 nm was achieved. MMAE conjugated and unconjugated anti-CD209 antibodies were used as analytes and prepared in the buffer of PBS (pH 7.4) with 0.05% Tween-20 and 0.2% BSA (PBSTB). A range of increasing conjugated and unconjugated IgGs (0-50 nM) concentrations was titrated to assess binding kinetics. Association and dissociation steps were monitored by sequentially dipping the biosensors into the analyte solution, followed by buffer-only wells. Data was processed and analyzed using ForteBio Octet analysis software, and the dissociation constant (K*d*) was determined by fitting the data to a 1:1 Langmuir binding model suitable for monovalent interactions.

### ADC conjugation

AB209 (∼3mg) was thawed on ice and diluted to a final volume of 500 µL in 50 mM HEPES buffer at pH 7.4) containing 5 mM EDTA. The antibody was partially reduced by adding tris (2-carboxyethyl) phosphine (TCEP) to a final concentration of 100 µM from a 50 mM stock solution, followed by incubation at 37 °C for 1 hour. Reduction efficiency and antibody integrity were assessed by LC-MS. The reaction mixture was buffer-exchanged using a Zeba 7 kDa MWCO desalting column to remove excess reducing agent. For payload conjugation, the partially reduced antibody was reacted with the linker-MMAE (MCE 646502-53-6). A 10-fold molar excess of linker-MMAE was added and incubated at 37 °C for 3 hours. Completion of conjugation was confirmed by LC-MS. The reaction mixture was purified through a Zeba 7 kDa MWCO column to remove unconjugated small molecules, yielding the final antibody-drug conjugate (ADC) preparation for subsequent analyses. G2-ADC was made using NHS ester chemistry. Briefly, 90 µL of Protein A-purified antibody (clone 242700C11, Proteintech) was transferred to a microcentrifuge tube and buffered by addition of 10 µL of 1 M sodium bicarbonate. NHS-PEG4-VC-MMAE (10 mM stock) was added at a 6× molar excess relative to antibody. The reaction was incubated with gentle rotation overnight at 4 °C. Following conjugation, excess unconjugated drug was removed using a Zeba™ 7 kDa molecular weight cutoff desalting column according to the manufacturer’s instructions. Antibody concentration after conjugation was determined using BCA assay(55).

### In vitro and Ex vivo ADC cytotoxicity assay

Luciferase-expressing target cells were maintained under standard conditions (37 °C, 5% CO₂) and seeded at 5,000 cells per well in white, opaque-bottom 96-well plates (100 µL/well). Serial dilutions of the ADC 3-fold series; typical range 0.03-300 nM were prepared in complete medium. Vehicle and non-binding isotype ADC controls were included and treatments were done in triplicate and plates were incubated for 96 h unless otherwise indicated. For viability readout, D-luciferin potassium salt was added directly to each well to a final concentration of 150 µg/mL. Plates were incubated at 37 °C for 10 min to allow substrate equilibration, then luminescence was recorded on a multimode plate reader using luminescence mode. Raw relative light units (RLU) were normalized to the vehicle control (=100% viability) to calculate viability percentage. Data are reported as mean ± S.D. from ≥3 independent experiments, each with technical triplicates. Primary AML samples with greater than 80 percent viability were incubated as mentioned earlier with similar conditions.

### In vivo studies

For the in vivo study in NOMO-1 disseminated model, 1e6 NOMO-1 cells were administered by tail vein injection to NSG (NOD.Cg-*Prkdc^scid^ Il2rg^tm1Wjl^/*SzJ, Taconic) mice. Female mice were used for the study. Seven days after injection of NOMO-1 cells, bioluminescence imaging was performed to monitor tumor burden. On day 8 post cell inoculation (considered day 0 of the treatment study), the treatment study was initiated. Mice were randomized into four treatment groups (n=6) based on the average BLI signal. The treatment arms included: 1) vehicle control (100 µL saline), 2) 8 mg.kg^−1^ of non-targeting IgG-MMAE 3) 4 mg.kg^−1^ ADC209, and 4) 8 mg.kg^−1^ ADC209 were administered intraperitoineally on days 8, 15, and 22, respectively. Tumor growth in each mouse was monitored weekly using BLI(35). Body condition score, mobility, and body weight were monitored every other day. After euthanasia, bone marrow was harvested and used for flow cytometry analysis of the CD209 population in relapsed mice after treatment.

### Statistical Analysis

We used GraphPad Prism 8 and R for statistical analysis. All data are presented as mean ± SD unless otherwise indicated. A two-tailed P value < 0.05 was considered as statistically significant. In vitro cytotoxicity was performed with at least three technical replicates. Dose-response curves were fit using nonlinear regression to calculate IC₅₀ values where applicable. For in vivo studies, mice were randomized into treatment groups based on baseline bioluminescence signal. Survival differences between treatment groups were assessed using the log-rank (Mantel-Cox) test. Dose-dependent survival effects were evaluated using a log-rank test for trend, and early survival differences were additionally assessed using the Gehan-Breslow-Wilcoxon test. For proteomics analyses, differential protein abundance was assessed using unpaired two-tailed Student’s t tests. Proteins were considered significantly altered if they met both statistical significance (P < 0.05) and effect size criteria (|log₂ fold change| ≥ 2), unless otherwise specified.

### Data and Code availability

The mass spectrometry proteomics data have been deposited to the ProteomeXchange Consortium via the PRIDE partner repository with the dataset identifier PXD072395.

Relevant code for target expression analysis has been deposited at GitHub: https://github.com/wiitalab/Multi-gene-single-cell-expression-atlas

