## Supplementary material for "Aberrant surface localization of intracellular proteins in AML expands the immunotherapeutically targetable landscape": All


Barpanda et al.


#### Contents:


Supplementary Figures 1-8 and legends

Supplementary Tables 1-5 legends (Tables attached as separate Excel files)

Supplementary Tables 6-7 and legends

Supplementary References

### Supplementary Figures 1-7 and legends

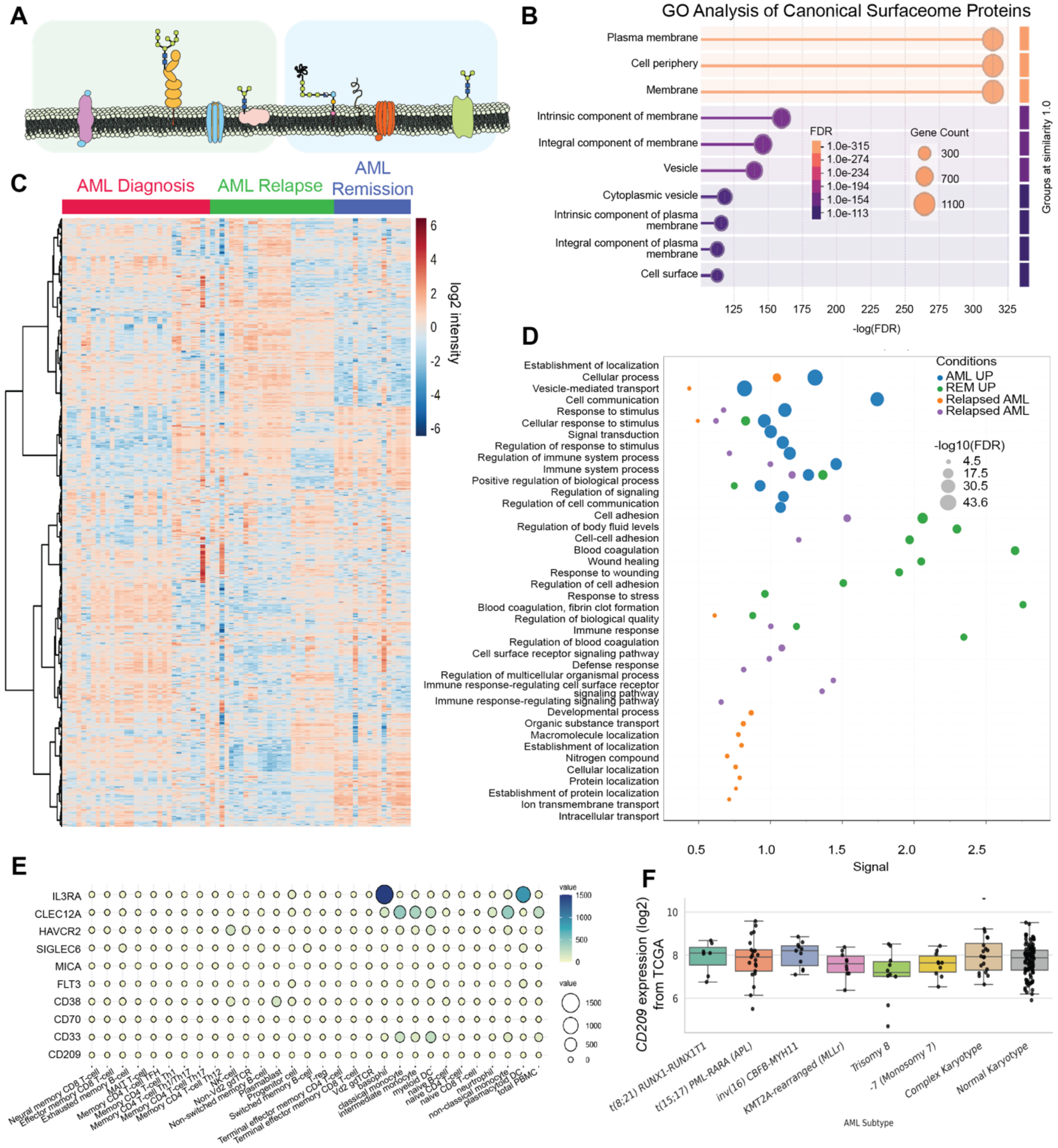



**Supplementary Fig 1. The surface landscape of primary AML**

(**A**) Schematic showing the AML surfaceome, comprising plasma membrane proteins with extracellular domains accessible to cell-surface labeling(1). (**B**) Gene Ontology (GO) cellular component enrichment analysis of canonical surface protein extraction, showing strong overrepresentation of plasma membrane, cell periphery, and integral membrane components. Dot size indicates gene count and color denotes FDR.

(**C**) Unsupervised hierarchical clustering of canonical surface protein abundances across newly diagnosed AML (AML Diagnosis), relapsed AML (AML Relapse), and remission samples (AML Remission). The normalized surfaceome expression separate AML from remission with partial transformation between new diagnosis and relapse. (**D**) GO biological process enrichment of canonical surface proteins across disease states, highlighting pathways with a strong correlation with disease state. Bubble size reflects –log10(FDR). (**E**) Monaco immune cell atlas analysis comparing well-known AML surface targets across major immune cell populations reveals their presence in several non-specific immune cells while, CD209 exhibits the highest specificity with minimal expression across non-malignant immune compartments. (**F**) CD209 surface expression across molecularly defined AML subtypes from TCGA, demonstrating broadly preserved expression independent of cytogenetic or mutational class.

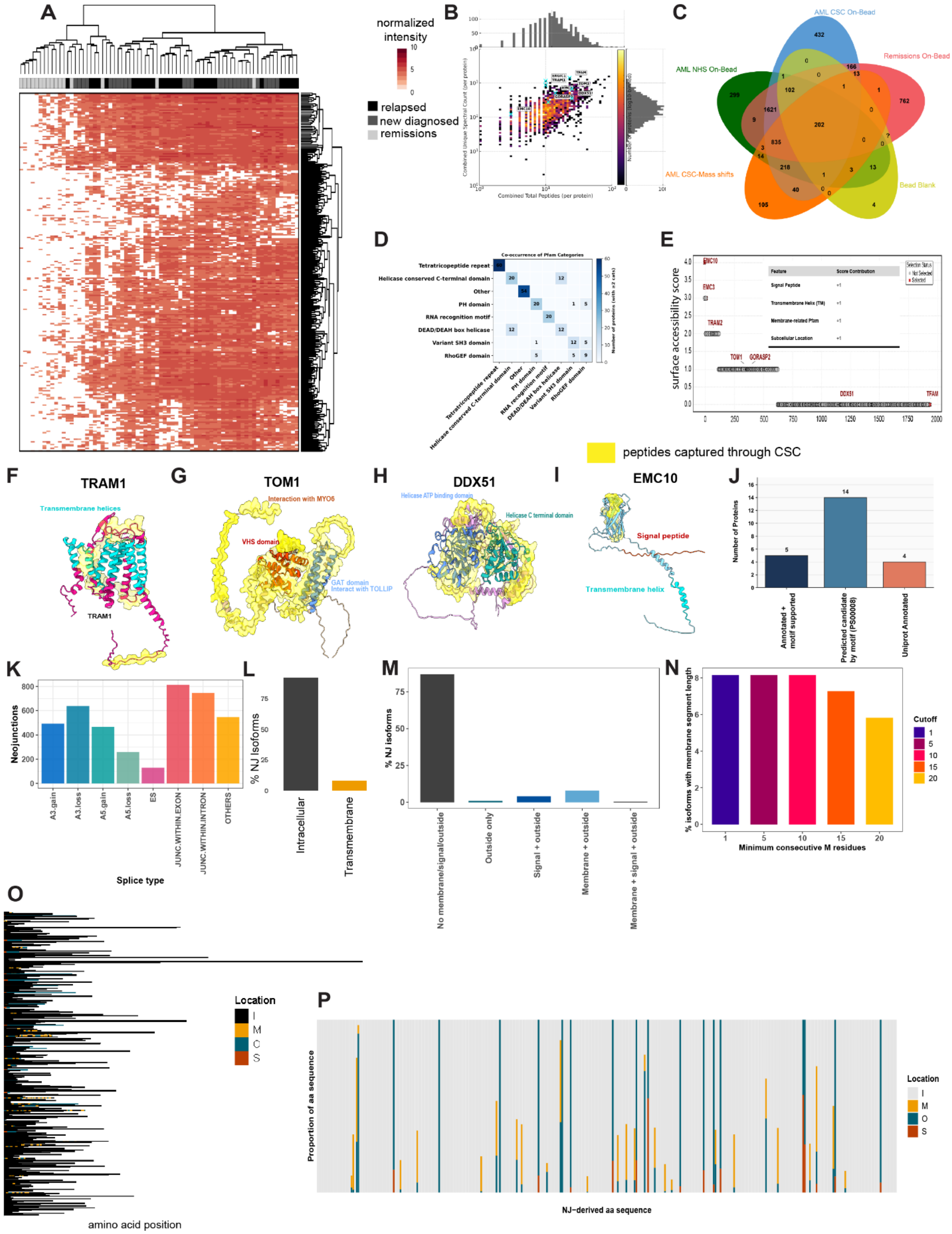



| Feature | Score Contribution |
| --- | --- |
| Signal Peptide | +1 |
| Transmembrane Helix (TM) | +1 |
| Membrane-related Pfam | +1 |
| Subcellular Location | +1 |

**Supplementary Figure 2. Unbiased AML surfaceomics reveals widespread non-canonical protein localizations.**

(**A**) Heatmap showing a large set of non-canonical surface proteins consistently detected on AML but largely absent in remission, with similar patterns across newly diagnosed and relapsed samples, indicating stable AML-associated surface accessibility. (**B**) Peptide-level analysis reveals a strong relationship between total proteome coverage and CSC-derived surface peptides along with the number of unique spectra, supporting confident surface detection. (**C**) Venn diagram showing shared and unique proteins identified by AML CSC and NHS on-bead digestion, PNGase F-released CSC peptides searched with a +0.984 Da asparagine mass shift, remission on-bead digestion, and bead-only controls(2). Numbers indicate protein counts. (**D**) Pfam domain co-occurrence analysis of non-canonical surfaceome proteins shows structured enrichment of RNA-binding, helicase, kinase, and zinc finger domains. (**E**) A composite surface accessibility score integrating sequence features and subcellular annotations enables systematic prioritization of non-canonical candidates across the entire set of detected proteins. (**F–I**) Structural mapping of CSC-captured peptides onto protein structures demonstrates distributed coverage across folded and membrane-interacting regions. (**J**) Distribution of N-myristoylation site among 1402 proteins analyzed; 1381 showed no evidence of N-myristoylation based on sequence motif or Uniprot annotation. A small subset of 23 proteins exhibited N-myristoylation-related evidence, as supported by the presence of the N-myristoylation motif and/or Uniprot annotation. (**K**) Neo-junction analysis(3) reveals widespread alternative splicing in AML primary samples dominated by alternative splice site usage, with limited generation of canonical signal peptides or transmembrane domains. Predicted topology strings from DeepTMHMM prediction outputs were used to evaluate the subcellular topology of neojunction (NJ)-derived amino acid sequences. In these topology annotations, each residue is assigned a positional state: intracellular (I), membrane (M), outside/extracellular (O), or signal peptide (S). (**L**) Bar plot showing the percentage of NJ-derived isoforms classified as intracellular versus transmembrane-containing. Isoforms were classified as transmembrane if their predicted topology string contained a contiguous run of at least 10 membrane-state residues. (**M**) Distribution of NJ-derived isoforms across topology classes defined by the presence or absence of signal peptide (S), outside/extracellular (O), and membrane (M) states. Categories include isoforms with no membrane/signal/outside annotation, outside-only, signal-plus-outside, membrane-plus-outside, and membrane-plus-signal-plus-outside topologies. (**N**) Sensitivity analysis showing the percentage of isoforms with a predicted membrane segment as a function of the minimum required length of a contiguous M run. Thresholds of 1, 5, 10, 15, and 20 consecutive membrane-state residues were evaluated. (**O**) Per-residue topology map of all NJ-derived amino acid sequences. Each horizontal row represents one NJ-derived isoform, with the x-axis indicating amino acid position and tile color denoting predicted location: intracellular (I, black/gray), membrane (M, gold), outside (O, teal), or signal peptide (S, red-brown). (**P**) Stacked bar plot showing the proportional topology composition of each NJ-derived amino acid sequence. For each isoform, the fraction of residues assigned to I, M, O, or S was calculated from the full topology string.

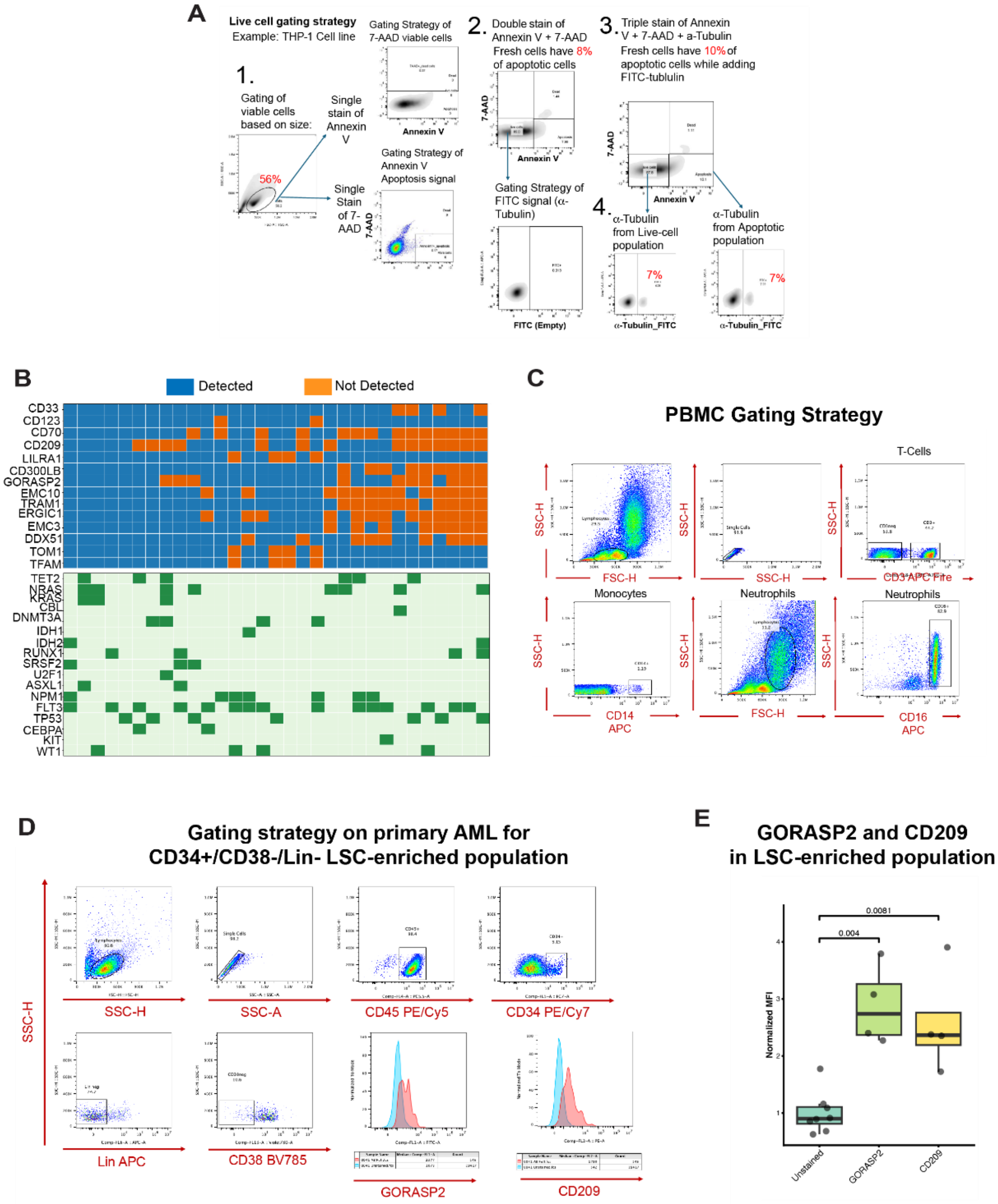


**Supplementary Figure 3. Flow cytometry validation of canonical and non-canonical AML surface targets.**

(**A**) Flow cytometry gating strategy to validate the unique canonical and non-canonical targets identified. Viable cells were gated by FSC/SSC and 7-AAD exclusion, with Annexin V used to identify apoptotic cells. Double and triple staining (Annexin V, 7-AAD, α-tubulin) shows that surface detection is not driven by apoptotic or membrane-compromised cells; α-tubulin signal is largely detected in Annexin V-positive populations. (**B**) Heatmap showing validation of surface expression and consistent identification of canonical AML antigens (e.g., CD33, CD123, CD70, CD209) and reproducible detection of multiple non-canonical surface proteins (e.g., GORASP2, EMC10, TRAM1, TOM1, DDX51, TFAM) across a cohort of 31 primary AML samples with various mutation status. (**C**) Gating strategy for major peripheral blood immune cell populations used for comparative surface expression analysis. (**D**) Gating strategy for leukemic stem cell-enriched population (CD34+/CD38-/Lin-) and subsequent CD209 and GORASP2 staining. (**E**) Flow cytometry quantification based on normalized fold-change MFI for CD209 and GORASP2 staining in LSC-enriched population. N=5 primary samples, *p*-value by two-tailed Wilcoxon test.

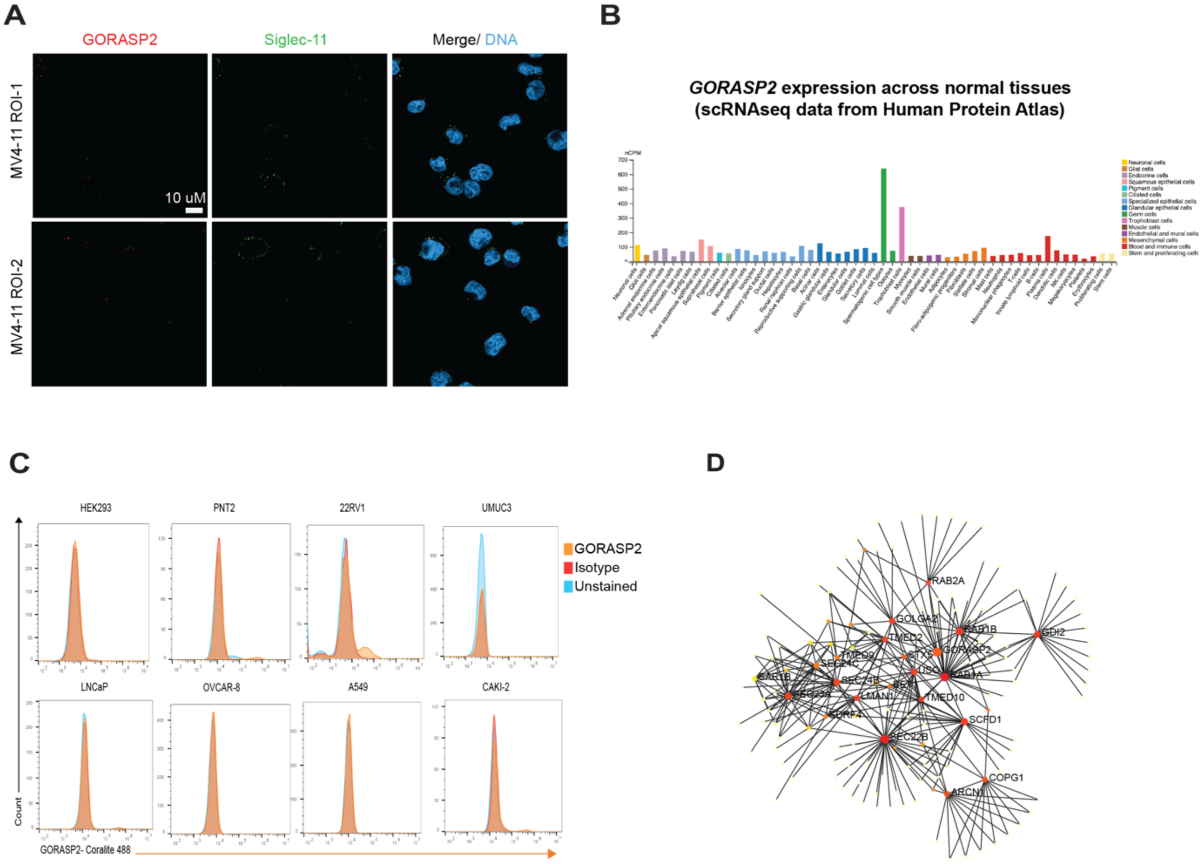


**Supplementary Figure 4. Orthogonal validation of surface localization and AML specificity of GORASP2**

(**A**) Super-resolution microscopy of fixed(4,5), non-permeabilized MV4-11 AML cells stained for GORASP2 (red) and the canonical myeloid surface marker Siglec-11 (green), with DNA counterstain (blue). Representative regions of interest show punctate surface GORASP2 signal with spatial co-localization with Siglec-11. (**B**) scRNA-seq based-expression data for *GORASP2* across normal cell types in the Human Protein Atlas (accessed February 5, 2026). (**C**) Flow cytometric analysis of GORASP2 surface staining across non-hematopoietic cell lines (HEK293, PNT2, 22RV1, UMUC3, LNCaP, OVCAR-8, A549, CAKI-2) shows no detectable signal above unstained or isotype controls. (**D**) Quality control of endogenous GORASP2 co-immunoprecipitation followed by LC-MS demonstrating recovery of the majority of known GORASP2 interacting proteins, confirming assay specificity.

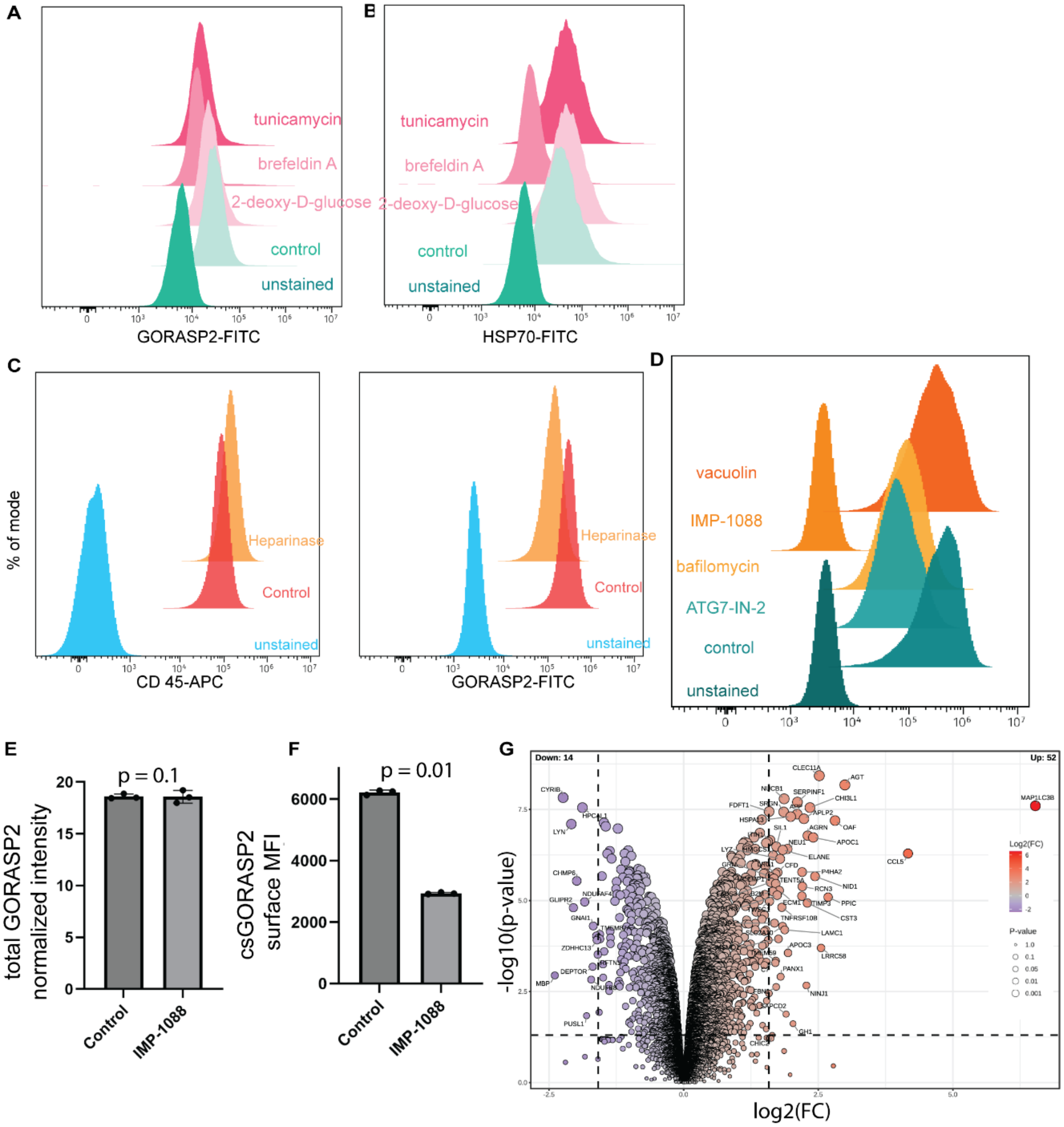



**Supplementary Figure 5. Effects of stress, heparinase and trafficking inhibitors on cell-surface GORASP2.**

**(A-B)** Representative flow cytometry histograms showing surface GORASP2 (left) and HSP70 (right) following treatment with tunicamycin (0.75 µg/mL), brefeldin A (1.5 µg/mL), or 2-deoxy-D-glucose (3 mM), alongside DMSO and unstained controls in THP-1. Representative of n = 3 biological replicates. **(C)** Flow cytometry profiles of surface CD45 and GORASP2 following heparinase treatment(6) in THP-1 lines. **(D)** Cell surface GORASP2 expression following 72-hour treatment with vacuolin-1 (2.5 µM), IMP-1088 (100 nM), bafilomycin A1 (10 nM), or ATG7-IN-2 (1µM) in THP-1(7). **(E)** Total GORASP2 expression from whole cell proteomic analysis. **(F)** cell-surface GORASP2 expression from flow cytometry data in control and IMP-1088-treated THP-1 cells. Representative of n = 3 biological replicates (A-F). **(G)** Volcano plot of proteomic changes following IMP-1088 treatment in THP-1 cells, highlighting increased MAP1LC3B abundance.

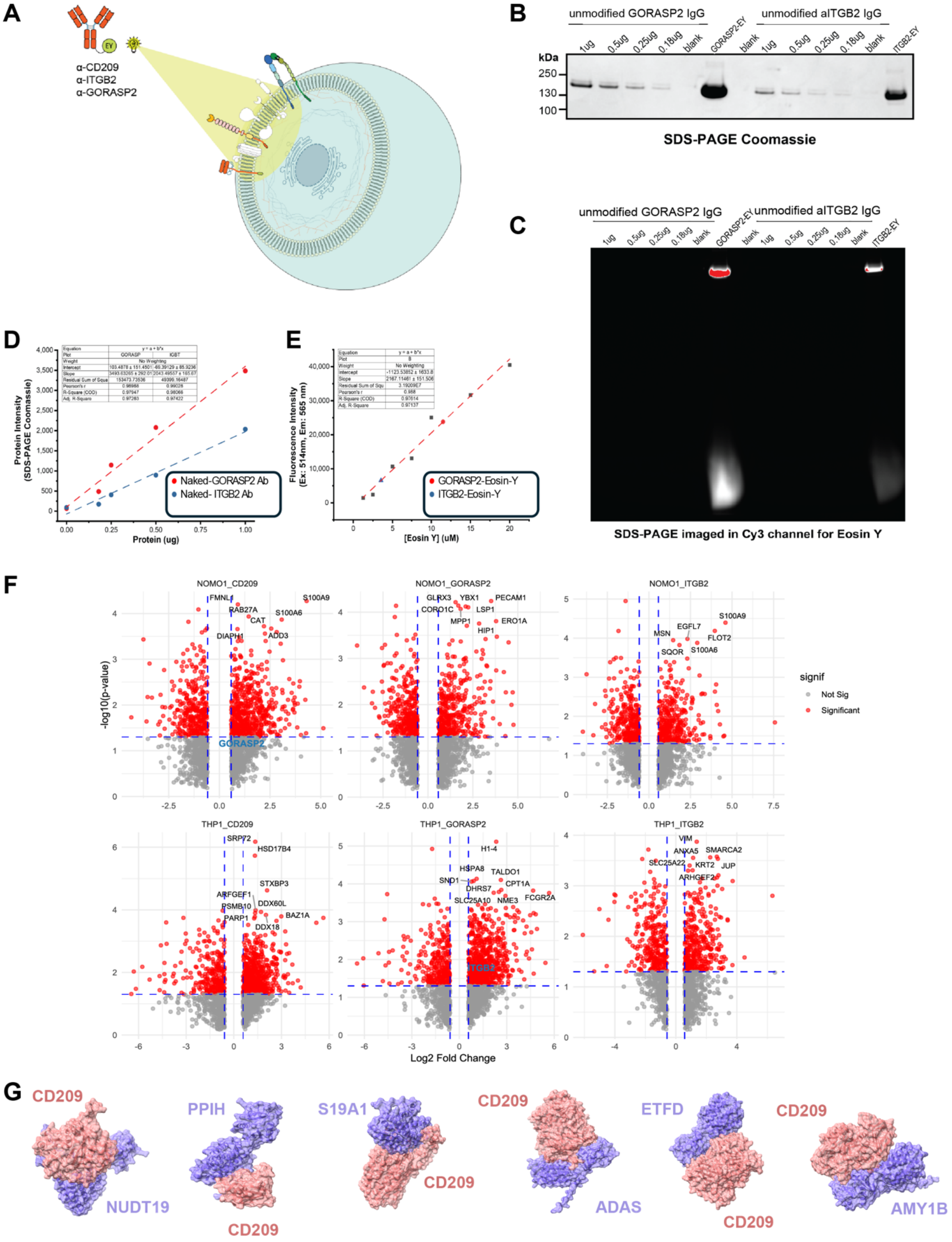



**Supplementary Figure 6. Validation of EY-conjugated antibodies and MultiMAP proximity labeling**

(**A**) Schematic of the MultiMAP(8) workflow using EY-conjugated antibodies targeting CD209, ITGB2, or GORASP2 to enable localized photocatalytic labeling of proximal surface proteins. (**B**) Coomassie-stained SDS-PAGE of unmodified and EY-conjugated antibodies across a titration range, confirming preserved antibody integrity after EY conjugation. (**C**) In-gel fluorescence of the same samples confirms EY incorporation, with signal increasing with antibody input. (**D**) Quantification of EY labeling efficiency (fluorescence normalized to protein amount) showing approximately linear EY loading across concentrations and comparable conjugation behavior between antibodies. (**E**) EY standard curve relating fluorescence intensity to EY concentration, used to estimate effective EY loading on conjugated antibodies. (**F**) Volcano plots of MultiMAP proximity proteomes in NOMO-1 cells for CD209, GORASP2, and aITGB2 relative to isotype control. Significant enrichment reveals target-specific surface neighborhoods captured by proximity labeling. (**G**) Representative Chai 1-predicted structural models(9) used to evaluate surface accessibility and predicted interaction interfaces of CD209-associated neighborhoods, highlighting non-canonical candidates with structurally plausible extracellular accessibility and proximity to CD209 extracellular domain. Shown are the number 1 to 6-ranked outputs across all potential interactors from MultiMap data based on Chai-1 interaction scoring (i.e. potential interactors not limited to the highest-confident, frequent interactors as shown in Fig. 5J, but instead all proteins identified in the MultiMap dataset).

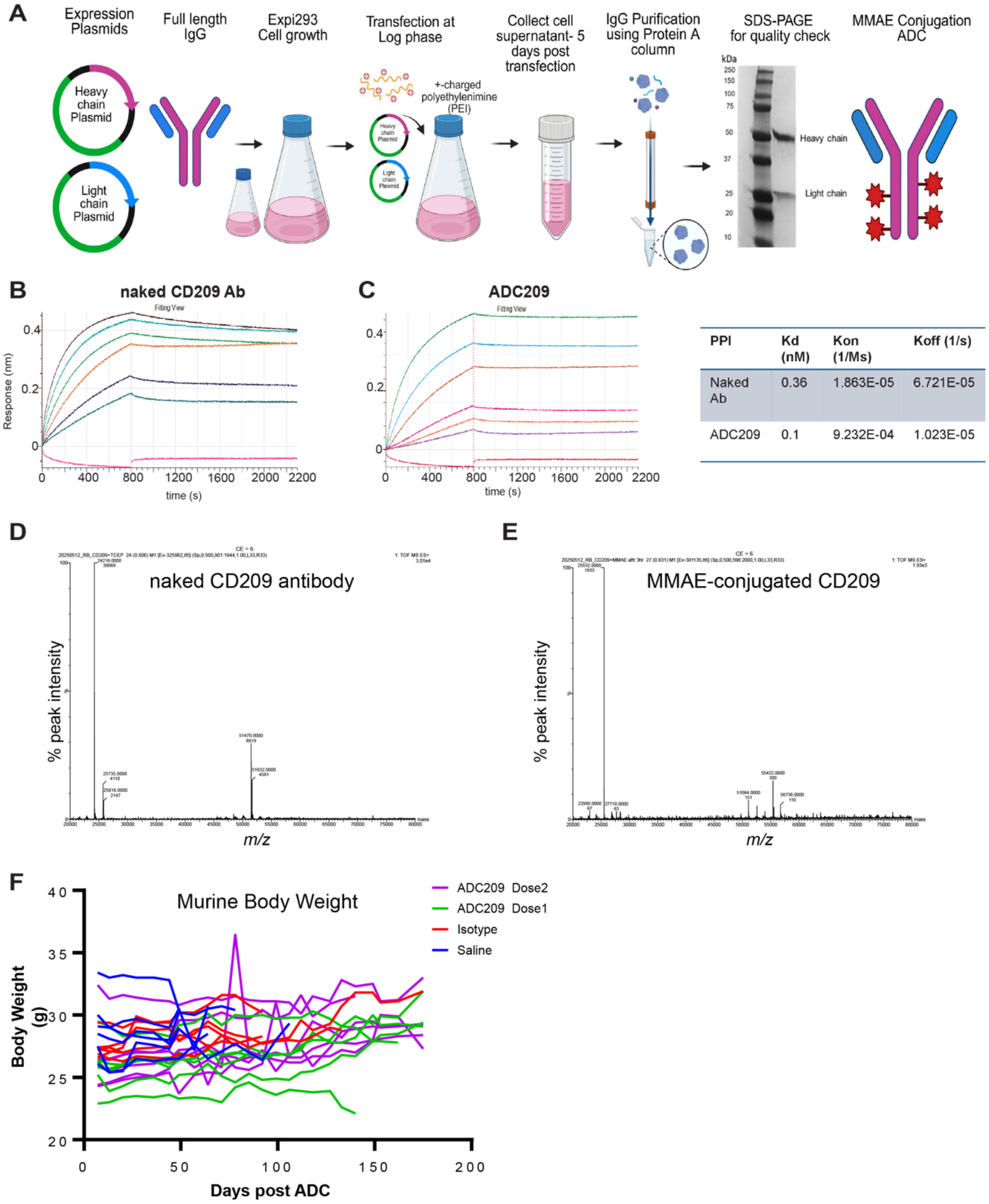


| PPI | Kd (nM) | Kon (1/Ms) | Koff (1/s) |
| --- | --- | --- | --- |
| Naked Ab | 0.36 | 1.863E-05 | 6.721E-05 |
| ADC209 | 0.1 | 9.232E-04 | 1.023E-05 |

**Supplementary Figure 7. Generation and validation of CD209 antibody–drug conjugate**

(**A**) Schematic of CD209 ADC production workflow, including heavy- and light-chain expression in Expi293 cells, antibody purification by Protein A chromatography, SDS–PAGE quality control, and conjugation to MMAE to generate ADC209(10). (**B–C**) BLI curves for AB209 (B) and MMAE-conjugated CD209 (ADC209) (C) binding to recombinant CD209. Kinetic analysis demonstrates that high-affinity target binding is preserved following payload conjugation. (**D–E**) Intact mass spectrometry of naked CD209 antibody (D) and ADC209 (E). Observed mass shifts are consistent with successful MMAE conjugation relative to the unconjugated antibody. (**F**) Body weight monitoring of mice treated with saline, isotype control ADC, or ADC209 at two dose levels.

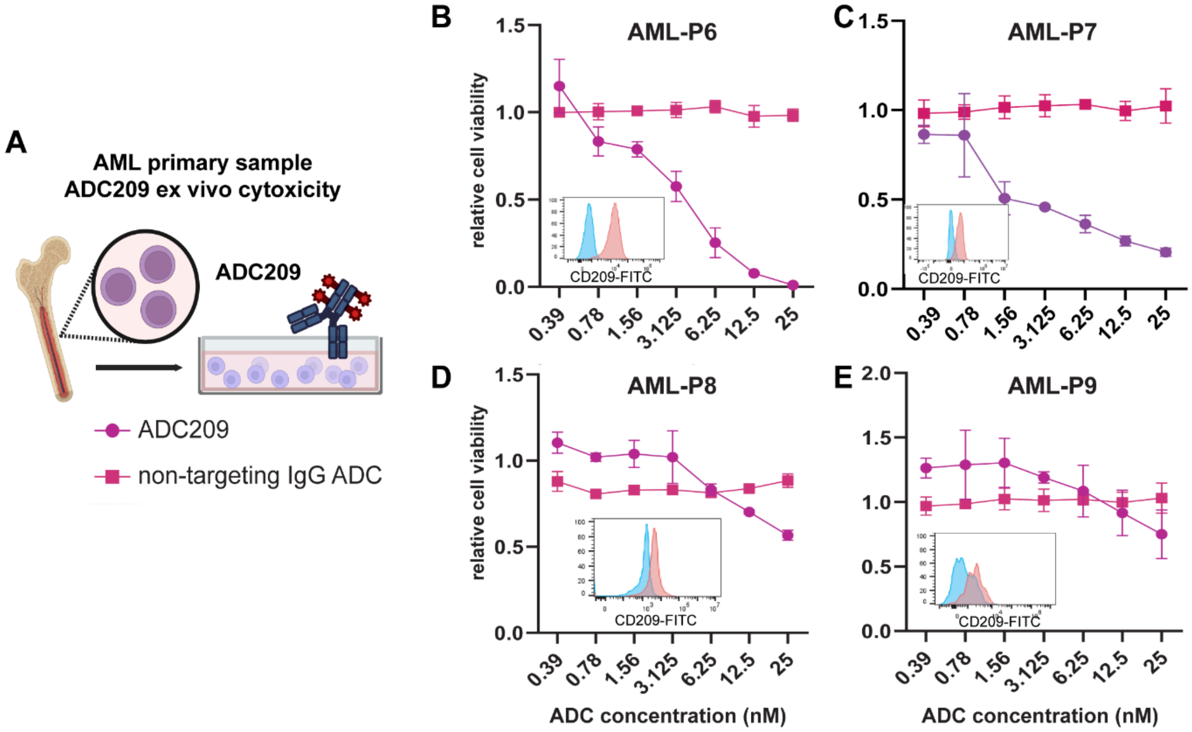


**Supplementary Figure 8. *Ex vivo* validation of ADC209**

(**A**) Schematic of the *ex vivo* cytotoxicity assay using primary AML blasts isolated from patient bone marrow aspirates and treatment with ADC209. (**B-E**) Ex vivo cytotoxicity of ADC209 in primary AML samples (AML-P6 to AML-P9), measured by cell-titer glow after 72 hours of treatment across increasing concentrations. n=3 technical replicates. Isotype IgG ADC is shown as a control. Insets show CD209 surface expression (red) by flow cytometry for each sample compared to isotype control (blue).

### Supplementary Tables

**Supplementary Table 1 (attached as separate Excel file): Primary sample information.** Table showing clinical, cytogenetic, molecular, and immunophenotypic characteristics of patient samples included in this study, as annotated in the UCSF Hematologic Malignancies Tissue Bank. The table summarizes patient demographics, sample type, disease burden, conventional cytogenetics, FISH findings, targeted molecular profiling (NGS Tier 1 and Tier 2), FLT3 PCR status, and immunophenotypic expression based on clinical diagnostic flow cytometry. **A**) newly diagnosed AML samples used for surface proteomics; **B**) relapsed AML samples used for surface proteomics; **C**) AML samples used for flow cytometry-based target validation.

**Supplementary Table 2 (attached as separate Excel file): Full dataset of surface proteomic data across AML samples. A**) Complete surface proteomic dataset using cell surface capture methodology underlying data in Figs. 1-2, across all AML newly diagnosed (AML_Dx), relapsed AML (AML_Rel), and AML in remission (AML_Rem) samples. Table includes Uniprot IDs, Gene Names, and data-dependent acquisition proteomic intensities across all samples for each identified protein. Column “C” indicates whether a given protein is annotated in the Uniprot or Swissprot database as being a plasma membrane-localized (“Yes”) or not (“No”). **B**) Quantitative comparison of proteomic data comparing AML_Dx and AML_Rem samples (related to Fig. 1C). **C**) Quantitative comparison of proteomic data comparing AML_Rel and AML_Rem samples (related to Fig. 1D). **D)** Quantitative comparison of proteomic data comparing AML_Rel and AML_Dx samples (related to Fig. 1E). Significance for B)-D) was defined as $p < 0.05$ with $|\log_2 \text{ fold change}| \geq 2$ for B) and C) and $|\log_2 \text{ fold change}| \geq 1.5$ for D).

**Supplementary Table 3 (attached as separate Excel file): Identifying potential non-canonical surface proteins from primary AML surface proteomics. A)** Surface proteomic data for 8 newly diagnosed AML samples processed with both NHS-biotin and cell surface capture (CSC) methods, compared to 16 AML remission samples (same data as shown in Table S2A), and 11 primary AML samples that were processed as if for surface proteomics but omitting the surface biotinylation step of the protocol (“blank” samples in Fig. 2D). Column “BJ” also shows list of known common contaminants in proteomic protocols that were excluded from the list of putative AML non-canonical surface proteins. **B**) List of 1402 proteins proposed to be enriched in AML non-canonical surface proteins based on identification only in primary AML samples using both CSC and NHS methods, but not observed in remissions, “blanks”, or known common contaminants. **C**) Primary sequence analysis showing proteins with predicted signal peptides among the 1402 proteins in B). **D**) Primary sequence analysis showing proteins with predicted transmembrane domains among the 1402 proteins in B).

**Supplementary Table 4 (attached as separate Excel file): GORASP2 IP-MS proteomics data.** Table including data from GORASP2 IP-MS experiment including all proteins identified in GORASP2 pulldown.

**Supplementary Table 5 (attached as separate Excel file): MultiMap surface interactome proteomics data.** Table showing proteins identified by MultiMAP proximity labeling using EY-conjugated GORASP2 (**A**), CD209 (**B**), and aITGB2 (**C**), each compared to EY-labeled isotype control. Each table includes data across the three analyzed AML cell lines (Nomo-1, MV4-11, THP-1). Additional information includes target-specific neighborhood, quantitative metrics, and annotations used to define surface-associated protein neighborhoods. Significance for MultiMap-based interactors was defined as $p < 0.05$ with $|\log_2 \text{ fold change}| \geq 2$.

**Supplementary Table 6: ADC209 in vitro cytotoxicity data.**

| | | CD209 ADC | | 2º Ab CD209 ADC | | Isotype-ADC | | | |
|---|---|---|---|---|---|---|---|---|---|
| **Cell line** | **Tumor Type** | **$IC_{50}$ (nM)** | **SEM** | **IC50 (nM)** | **SEM** | **IC50 (nM)** | **SEM** | **P value ADC vs Isotype** | **P value 2º ADC vs Isotype** |
| MOLM14 | AML | 1.83 | 0.10 | 0.96 | 0.10 | 11.22 | 0.49 | 0.002 ** | 0.0016 ** |
| NOMO1 | AML | 1.61 | 0.12 | 5.91 | 0.55 | 25.61 | 0.06 | <0.0001 **** | 0.0020 ** |
| THP1 | AML | 1.64 | 0.02 | 1.10 | 0.45 | NA | NA | NA | NA |
| MV411 | AML | 2.37 | 1.28 | 2.21 | 0.46 | NA | NA | NA | NA |
| MOLM13 | AML | 7.20 | 0.94 | 2.28 | 0.55 | 22.12 | 3.18 | 0.0337 * | 0.0210 * |
| AMO1 | MM | NA | NA | | | | | | |
| MM1S | MM | NA | NA | | | | | | |
| JJN3 | MM | NA | NA | | | | | | |
| RAJI | Burkitt’s lymphoma | NA | NA | | | | | | |
| P2 | AML | 7.89 | 0.04 | | | | | | |
| P3 | AML | 24.15 | 15.03 | | | | | | |
| P4 | AML | 2.42 | 1.21 | | | | | | |
| P5 | AML | 1.12 | 0.29 | | | | | | |

In vitro cytotoxic potency of CD209-targeted antibody–drug conjugates (CD209 ADC and 2° Ab CD209 ADC) compared with isotype control ADC across AML and multiple myeloma cell lines and primary AML patient samples, as measured by luciferase assays. $IC_{50}$ values (nM) and standard error of the mean (SEM) were determined from non-linear regression fits of dose-response curves from at least three independent experiments. *p*-values for “ADC vs Isotype” and “2° ADC vs Isotype” were calculated using unpaired Welch’s *t*-tests comparing $IC_{50}$ values for each CD209-targeted ADC to the isotype control ADC in the same cell line. “NA” indicates conditions where $IC_{50}$ values could not be reliably determined because of no killing by isotype-ADC. *$p<0.05$, **$p<0.01$, ***$p<0.005$, ****$p<0.001$

**Supplementary Table 7. GORASP2 ADC in vitro cytotoxicity data.**

| Cell line | GORASP2 ADC | | | Isotype-ADC |
|---|---|---|---|---|
| | **Tumor Type** | **$IC_{50}$ (nM)** | **SEM** | |

| | | | | |
|---|---|---|---|---|
| NOMO1 | AML | 1.617333 | 0.116536 | NA |
| NOMO1KO | AML | NA | NA | NA |
| THP1 | AML | 1.633667 | 0.022013 | NA |
| MV411 | AML | 2.371233 | 1.279475 | NA |

In vitro cytotoxic potency of the GORASP2-targeted ADC compared with isotype control ADC in AML cell lines, as measured by luciferase assays. $IC_{50}$ values (nM) and SEM were obtained from non-linear regression fits of dose-response curves from at least three independent experiments. “NA” indicates conditions where $IC_{50}$ values could not be reliably determined because of no killing by isotype-ADC.
